# Predicting transcriptome-wide responses to genetic and chemical perturbations from a small gene panel

**DOI:** 10.64898/2026.12.01.770668

**Authors:** Thai Huu Loc Tran, Thi Van Nguyen, Van Thanh Le, Cong Khanh Nguyen, Duy Duong-Tran

**Author notes:** Corresponding author: Thai Huu Loc Tran.

## Abstract

Targeted readouts make single-cell perturbation screens cheaper but leave most genes to be predicted. Prediction from reference screens is limited because gene co-regulation differs between cell types. In CalPanel (calibrated panel), a panel of 800 genes selected on reference screens is measured in every perturbation, and about 100 perturbations with the largest panel response are sequenced in full to adapt a shrinkage covariance to the new cell type. In 13 test datasets of ten cell types, the agreement of predicted profiles with a held-out replicate reached a median of 1.05 times that between two measured replicates, compared with 0.57 without calibration, and exceeded nearest-neighbour regression, orthogonal matching pursuit and matrix completion in every dataset. Predictions with and without calibration reproduced 12 of 12 published pathway responses detected in the held-out replicate. In blood of 26 patients before and after immunotherapy, CalPanel reached 1.10, compared with 0.20 without calibration.

## Introduction

Pooled CRISPR screens with a single-cell transcriptomic readout link each perturbation to the expression profile of the cells that carry it [1–3]. Genome-scale screens have profiled millions of cells in a few cell lines [4–6]. These datasets serve as references to group genes into pathways and complexes and to train models that predict unmeasured perturbations [7, 8]. Sequencing the whole transcriptome of every cell limits the number of perturbations, cells and samples per screen, and this limit weighs most in primary cells and patient material.

Targeted readouts reduce this cost. Hybridisation capture [9], targeted Perturb-seq [10], probe-based assays [11] and imaging readouts [12, 13] measure panels of 100 to 1,000 genes. The response of the other genes must then be inferred. The L1000 platform infers unmeasured transcripts from 978 landmark genes [14], compressed sensing reconstructs profiles from composite measurements with a dictionary learned on full profiles [15], and low-rank matrix completion fills the missing entries of a partly observed matrix [16]. Each of these approaches requires full profiles that represent the responses of the target context.

Perturbation responses are correlated across genes because perturbations act on a limited number of shared transcriptional programs [4, 5, 17], and the gene-gene covariance of a reference dataset can supply these correlations. Programs differ between cell types, however, and genome-wide reference datasets exist for a handful of cell lines. When the target is a primary cell type, a differentiated cell type or a patient sample, no reference dataset matches it, and the accuracy of a reference covariance is unknown until the whole transcriptome is measured.

A targeted screen measures the panel of every perturbation before any decision on further sequencing has to be made. These panel measurements show which perturbations respond in the target context, and a small calibration set of perturbations sequenced across the whole transcriptome could supply the context-specific covariance that the reference datasets lack. Whether such a design saves sequencing depends on how many genes the panel needs and how many perturbations must be sequenced in full. This study aimed to determine whether a calibration set selected on panel measurements and combined with reference datasets of other cell types, a design termed CalPanel (calibrated panel), restores transcriptome-wide prediction in cell types without a reference dataset, how large the panel and the calibration set must be, how CalPanel compares with existing prediction and matrix completion methods and with shallower sequencing at the same cost, and whether it applies to patients sampled before and after treatment.

## Results

### Method and evaluation

CalPanel has four steps (Fig. 1) and operates on pseudobulk z-score profiles of each perturbation (Supplementary Fig. 1). A gene panel is selected on the reference datasets of cell types other than the target by greedy variance reduction (Supplementary Fig. 2), with a size fixed in advance by leave-one-dataset-out cross-validation (Supplementary Fig. 3, Supplementary Fig. 4). Every perturbation of the target screen is measured on the panel, and the perturbations with the largest panel response form the calibration set, which is sequenced across the whole transcriptome (Supplementary Fig. 5). Ridge regression predicts the genes outside the panel from the panel genes with a covariance that shrinks the calibration-set covariance toward the covariance of a reference dataset, and the shrinkage intensity, the reference dataset and the ridge penalty are chosen by cross-validation within the calibration set (Supplementary Fig. 6). The fitted model is then applied to the panel profiles of all other perturbations. Published prediction and matrix completion methods served as comparators (Supplementary Fig. 7).

**Figure 1.**
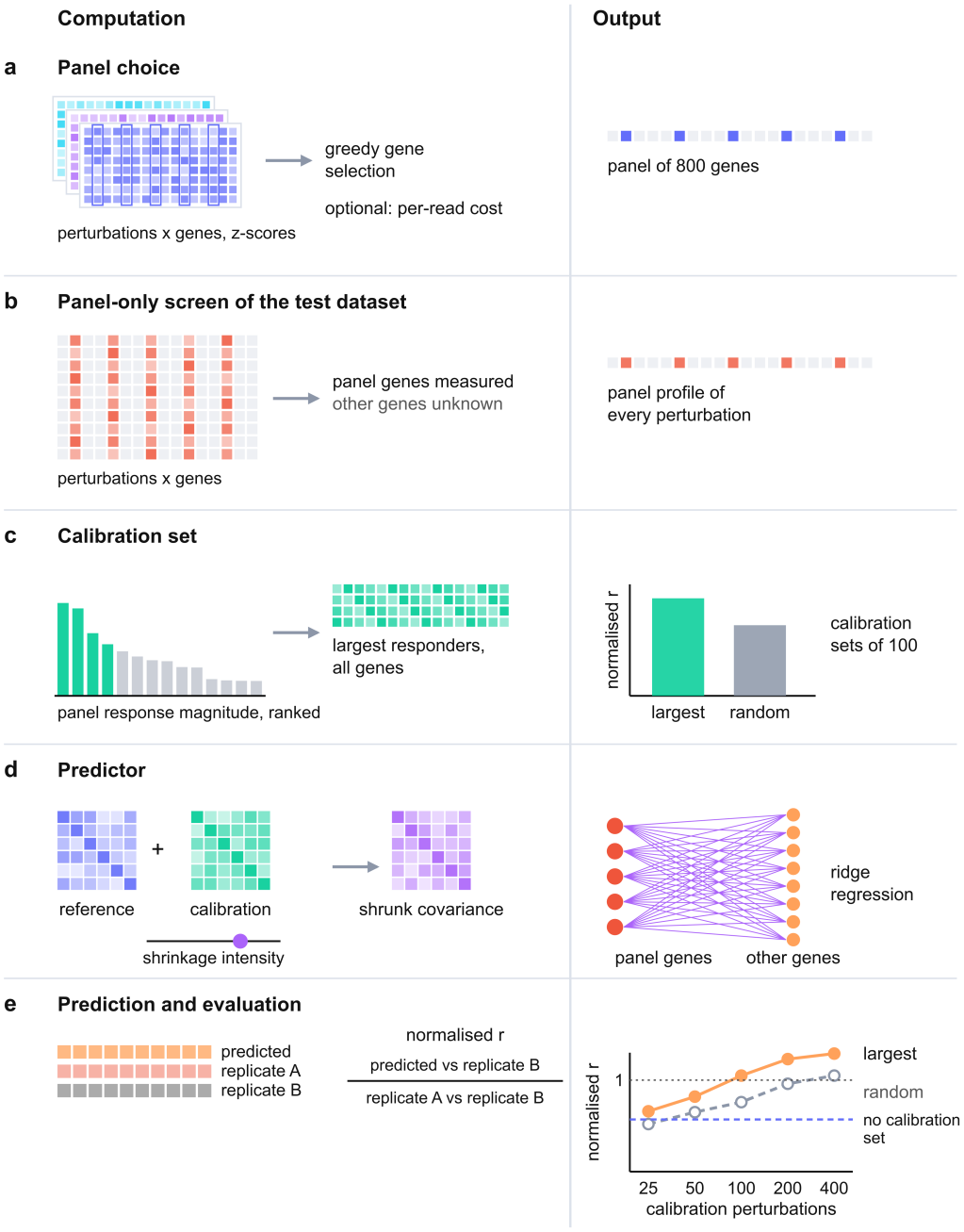
Overview of CalPanel. Left, computation. Right, output. (a) A gene panel is selected by greedy gene selection on the perturbation profiles (z-scores) of reference datasets of other cell types, optionally weighted by the read cost of each gene. (b) Every perturbation of the test dataset is measured on the panel genes only. (c) The perturbations with the largest panel response magnitude form the calibration set and are sequenced across all genes. Output, schematic replicate-normalised correlation with calibration sets of the largest responders and of random perturbations. (d) The covariances of a reference dataset and of the calibration set are combined into a shrunk covariance, from which ridge regression predicts the other genes from the panel genes. (e) The predicted profile and replicate A are each compared with replicate B, and the replicate-normalised correlation (normalised r) is their ratio. Output, schematic normalised r by number of calibration perturbations for the largest responders (filled circles), random perturbations (open circles) and no calibration set (dashed line). Dotted line, split-half replicate.

Six reference datasets were used: genome-wide CRISPR interference screens of K562, HCT116 and HEK293T cells and essential-gene screens of RPE1, HepG2 and Jurkat cells [4–6]. CalPanel was evaluated in 13 test datasets (Table 1): CRISPR interference in RPE1, HepG2, Jurkat, HCT116 and HEK293T cells, in KOLF2.1J induced pluripotent stem cells (iPSC) [18] and in primary CD4 T cells at rest and after 8 h and 48 h of stimulation [19], CRISPR activation in K562 cells [20] and drug treatment of K562, A549 and MCF7 cells [21]. When the test dataset and a reference dataset came from the same cell type, that reference dataset was excluded from every step. The cells of each perturbation were divided into split-half replicates A and B (Supplementary Fig. 1, Supplementary Fig. 8). The panel genes of replicate A served as input, and replicate B served as the held-out measurement. Accuracy is reported as the replicate-normalised correlation with replicate B (Methods).

**Table 1.**
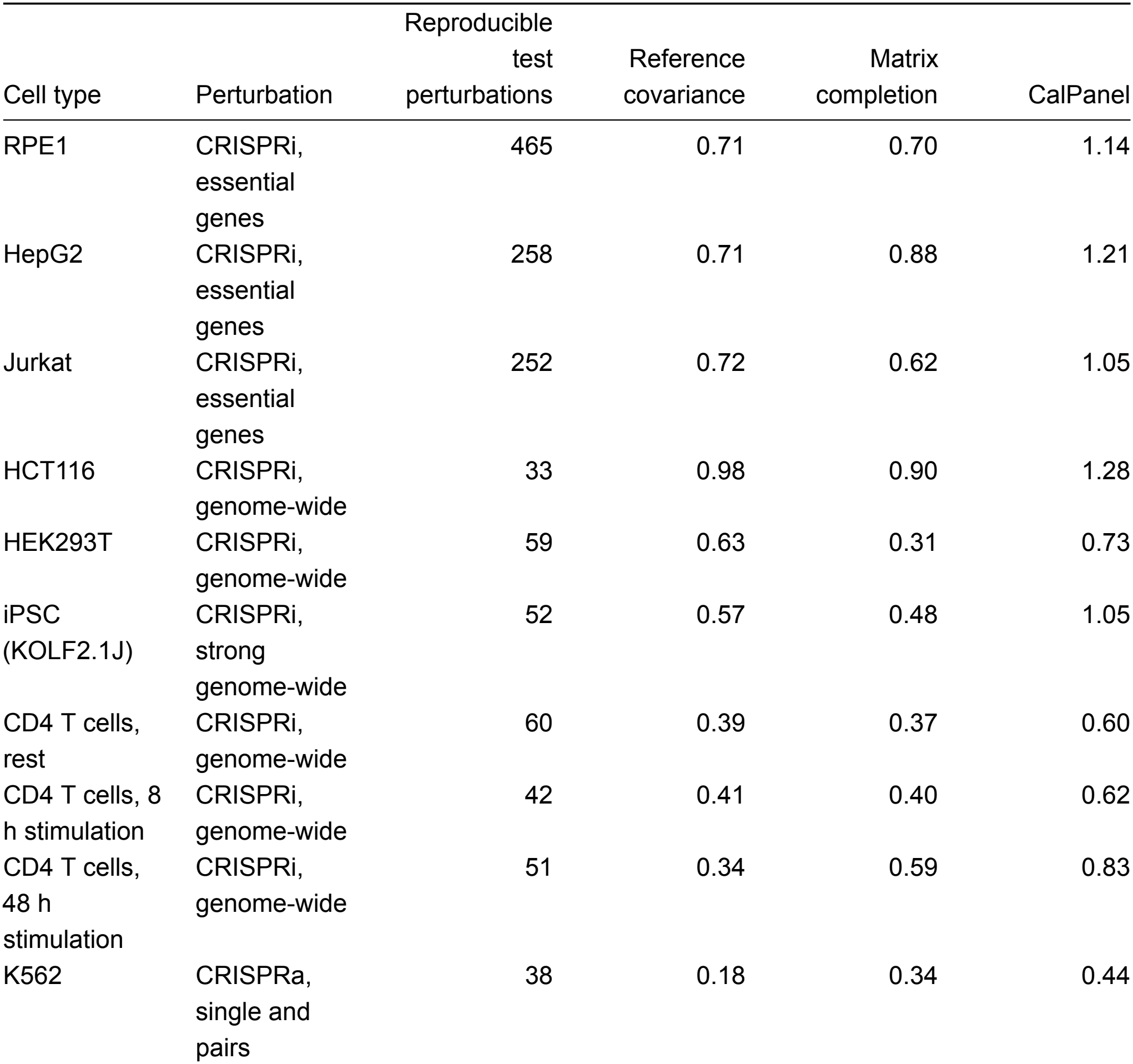
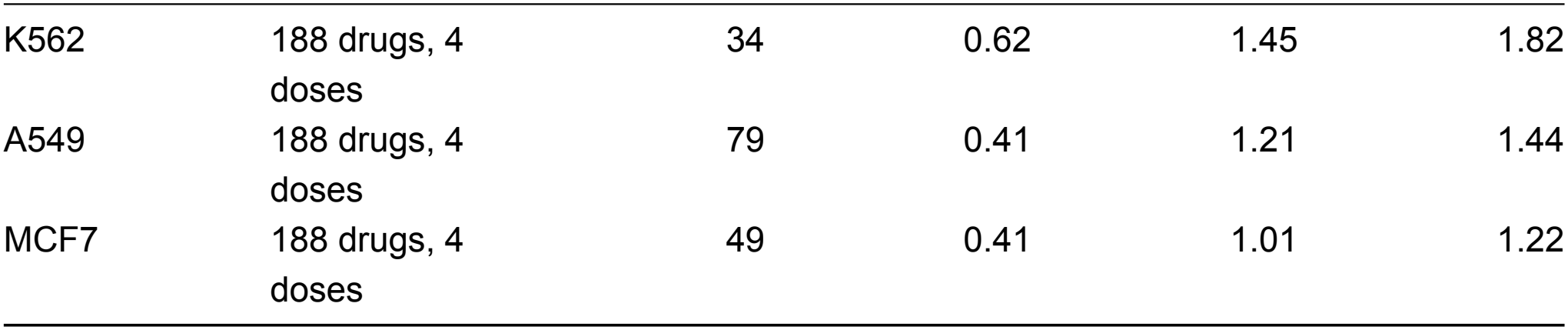
Test datasets and accuracy with 100 calibration perturbations.

### Panel size selected by leave-one-dataset-out cross-validation

In leave-one-dataset-out cross-validation over the five reference datasets with split-half replicates (Supplementary Fig. 3), the mean replicate-normalised correlation of the held-out datasets rose from 0.207 with 25 genes to 0.69 with 500, 0.76 with 800 and 0.814 with 1500 (Supplementary Fig. 4). The one-standard-error rule selected 800 genes, the smallest size whose mean lay within one standard error (0.057) of the largest mean. At 800 genes, single held-out datasets ranged from 0.662 to 0.998. All later analyses used panels of 800 genes.

### Reference covariance of other cell types predicts part of the response

Without a calibration set, ridge regression with the average covariance of the reference datasets of cell types other than the target reached a median replicate-normalised correlation of 0.57 (range 0.18 to 0.98) (Fig. 2). k-nearest-neighbour regression on reference perturbations [22] (Supplementary Fig. 7) reached 0.28 and orthogonal matching pursuit over reference perturbations [15, 23] reached 0.21.

**Figure 2.**
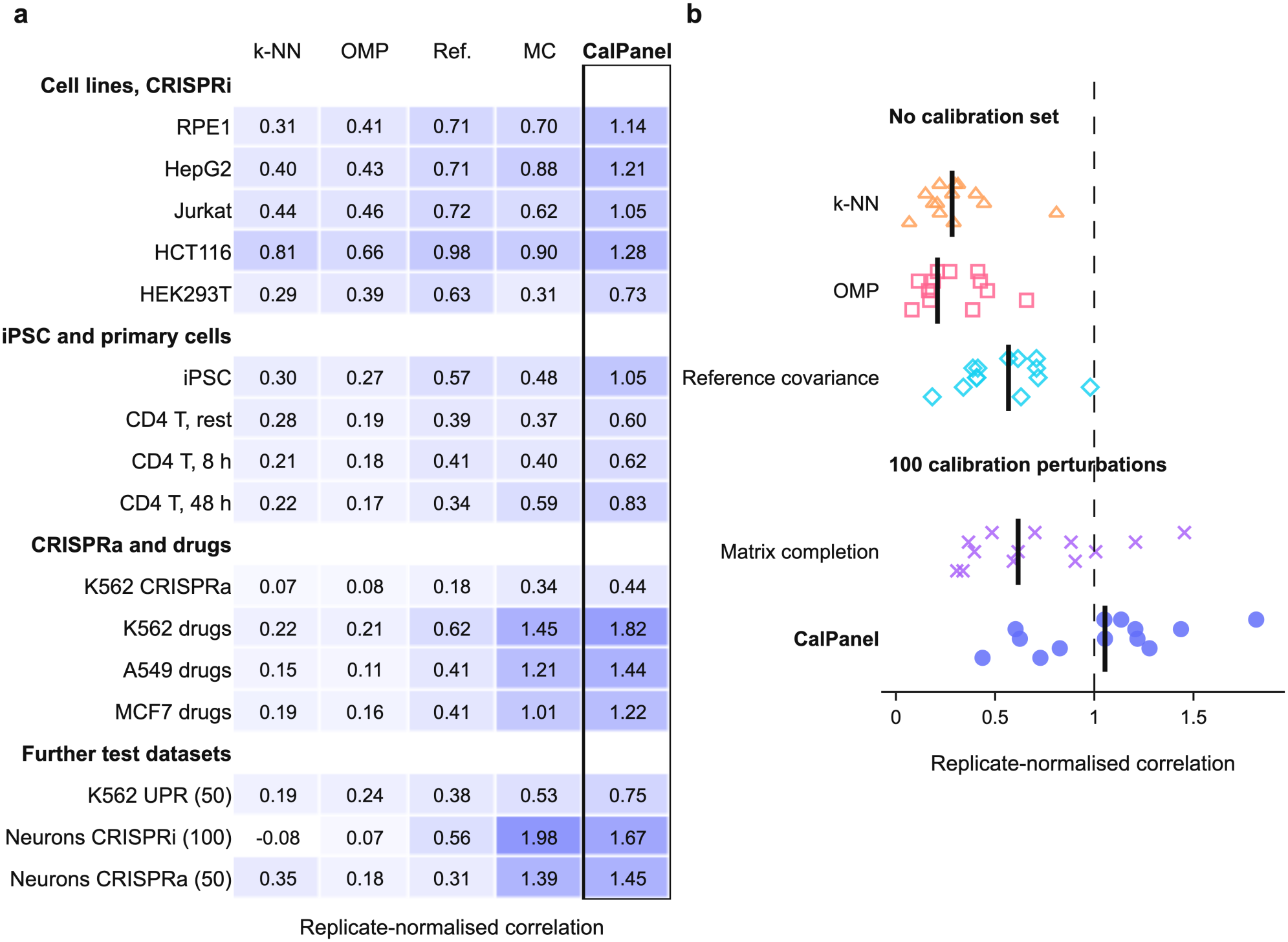
Accuracy in 13 test datasets and three further test datasets. Replicate-normalised correlation, mean over splits of the median over reproducible test perturbations. (a) Tiles give the value of each method in each test dataset, darker is higher. Further test datasets, mean over three splits with the calibration set size in parentheses, which is also used for matrix completion. k-NN, k-nearest-neighbour regression. OMP, orthogonal matching pursuit. Ref., reference covariance alone. These three use no calibration set. MC, matrix completion. CalPanel framed. (b) The 13 test datasets grouped by method, one point per test dataset (*n* = 13), with 100 calibration perturbations for matrix completion and CalPanel. Black bars, medians. Dashed line, split-half replicate. CRISPRi, CRISPR interference. CRISPRa, CRISPR activation. iPSC, induced pluripotent stem cells. UPR, unfolded protein response.

### A calibration set selected on panel measurements restores prediction in new cell types

With a calibration set of 100 perturbations, CalPanel reached a median replicate-normalised correlation of 1.05 (range 0.44 to 1.82) and 0.9 or more in 8 of 13 test datasets (Fig. 2, Table 1). It was more accurate than each of the three methods without a calibration set (reference covariance alone 13, k-nearest-neighbour regression 13 and orthogonal matching pursuit 13 of 13 test datasets, sign test, P = 2.4 × 10^−4^ for each, median difference from the reference covariance alone 0.43, 95% confidence interval 0.22 to 0.81). In RPE1 cells, the replicate-normalised correlation rose from 0.71 with the reference covariance alone to 1.14, in iPSC from 0.57 to 1.05, and in CD4 T cells after 48 h of stimulation from 0.34 to 0.83. The lowest values were observed in K562 cells with CRISPR activation (0.44) and in CD4 T cells at rest (0.60) and after 8 h of stimulation (0.62). Values above 1, observed in 8 test datasets, arise when the predicted profile is less noisy than one split-half replicate.

Both the calibration set and the reference datasets contributed. With the same 100 perturbations, the calibration-set covariance alone was less accurate than the shrinkage estimate in 13 of 13 test datasets, and the K562 reference dataset as the only shrinkage target was less accurate than the choice among reference datasets in 11 of the 11 test datasets outside K562 cells (Supplementary Table 1). The combination of selection and model chosen by leave-one-test-dataset-out ranking was within 0.05 of the most accurate combination in 12 of 13 test datasets, with a mean difference of 0.011 (Supplementary Table 2). When every perturbation of a test target was removed from all reference datasets, the median replicate-normalised correlation of CalPanel was 1.03, and the largest change in a test dataset was 0.05 (Supplementary Table 3).

### CalPanel is more accurate than matrix completion with the same calibration set

Low-rank matrix completion [16] of the whole-transcriptome calibration profiles and the test panel profiles reached a median replicate-normalised correlation of 0.62 with 100 calibration perturbations and was less accurate than CalPanel in 13 of 13 test datasets (sign test, P = 2.4 × 10^−4^, median difference 0.32, 95% confidence interval 0.23 to 0.43) (Fig. 2, Fig. 3). Adding reference profiles of other cell types to the matrix gave a median of 0.52. Kernel ridge regression with a Gaussian kernel fitted to the residuals of the ridge model, with its penalty chosen by cross-validation within the calibration set, was at most as accurate as the ridge model in 11 of 13 test datasets (Supplementary Table 4).

**Figure 3.**
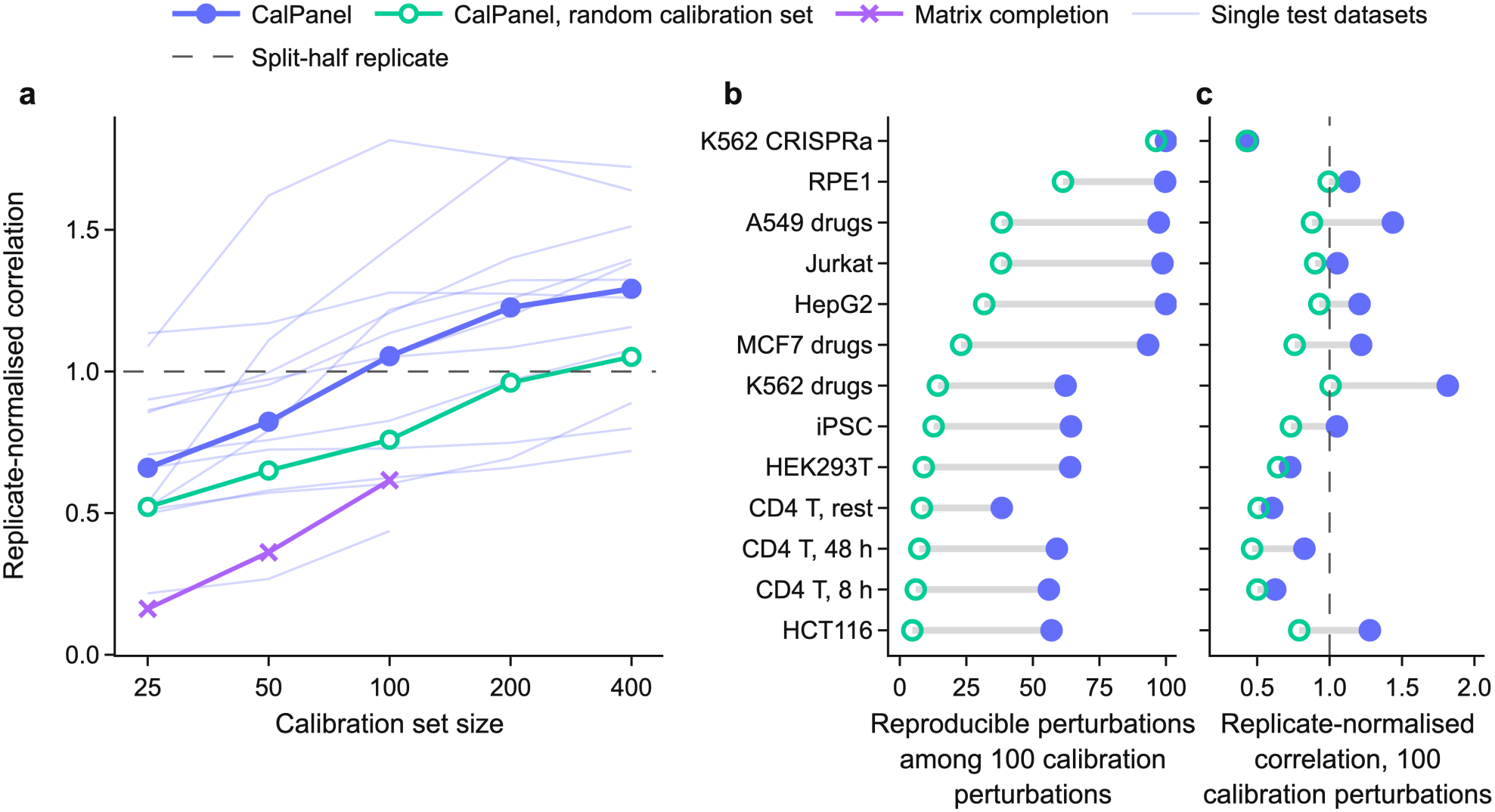
Size and selection of the calibration set. (a) Median replicate-normalised correlation over 13 test datasets (12 with 200 and 400 calibration perturbations) for CalPanel, for random calibration sets with the same model and for matrix completion, by calibration set size. Thin lines, single test datasets for CalPanel. Dashed line, split-half replicate. (b) Number of reproducible perturbations among 100 selected and 100 random calibration perturbations, by test dataset, ordered by the number among random calibration perturbations. (c) Replicate-normalised correlation with 100 selected and 100 random calibration perturbations, by test dataset, in the order of (b). Dashed line, split-half replicate. Values are means over three splits. CRISPRi, CRISPR interference. CRISPRa, CRISPR activation. iPSC, induced pluripotent stem cells.

### About 100 selected calibration perturbations are required

The median replicate-normalised correlation of CalPanel was 0.66 with 25 calibration perturbations, 0.82 with 50, 1.05 with 100, 1.23 with 200 and 1.29 with 400 (Fig. 3a). Calibration sets of 200 and 400 were evaluated in the 12 test datasets with enough candidates, without K562 cells with CRISPR activation. Random calibration sets of the same size, with the same model, reached 0.52, 0.65, 0.76, 0.96 and 1.05. Selection by panel response magnitude was more accurate than random selection with 100 calibration perturbations in 13 of 13 test datasets (sign test, P = 2.4 × 10^−4^, median difference 0.28, 95% confidence interval 0.09 to 0.49). A selected calibration set of 100 contained a median of 64 reproducible perturbations, compared with 14 in a random set (Fig. 3b), and selected sets were more accurate than random sets of 100 in single test datasets (Fig. 3c). With 25 and 50 calibration perturbations, matrix completion reached 0.16 and 0.36, and CalPanel was more accurate in 13 of 13 test datasets with 25 and in 13 with 50.

### Accuracy in further test datasets

With all settings fixed, CalPanel was applied to three further test datasets with fewer perturbations: CRISPR interference of genes of the endoplasmic reticulum and the unfolded protein response in K562 cells [2] and CRISPR interference and activation in neurons differentiated from iPSC [24], with calibration sets of 50, 100 and 50 perturbations. CalPanel reached a replicate-normalised correlation of 0.75 in K562 cells, 1.67 in neurons with CRISPR interference and 1.45 in neurons with CRISPR activation, compared with 0.38, 0.56 and 0.31 for the reference covariance alone (Fig. 2a, Supplementary Table 5). In K562 cells, matrix completion reached 0.53 and random calibration sets 0.66. In neurons, matrix completion reached 1.98 and 1.39 and random calibration sets 1.58 and 1.78, with 8 and 11 reproducible test perturbations per split. Over all 16 test datasets, CalPanel was more accurate than the reference covariance alone in 16 (sign test, P = 3.1 × 10^−5^). CRISPR knockout screens of melanoma cells under control, interferon gamma and T cell co-culture conditions [25] and the chromatin and metabolism sublibraries of the iPSC screen [18] contained fewer than 5 reproducible test perturbations in every split and could not be evaluated.

### Sign discordance of predicted differential expression

Differentially expressed (DE) genes were called among the genes outside the panel (Supplementary Fig. 8d). With 100 calibration perturbations, the calls of CalPanel contained a median of 15.1% of the DE genes of replicate B, compared with 5.1% for the reference covariance alone and 15.0% for matrix completion (Fig. 4a). Among calls with |*z*| > 3 in replicate B, the sign discordance was 0.1% to 3.0% for CalPanel, compared with 0.2% to 5.5% for the reference covariance alone and up to 26.1% for orthogonal matching pursuit (Fig. 4b). The sign discordance between replicates A and B, which bounds what a perfect prediction can reach, ranged from 0.0% to 0.4%.

**Figure 4.**
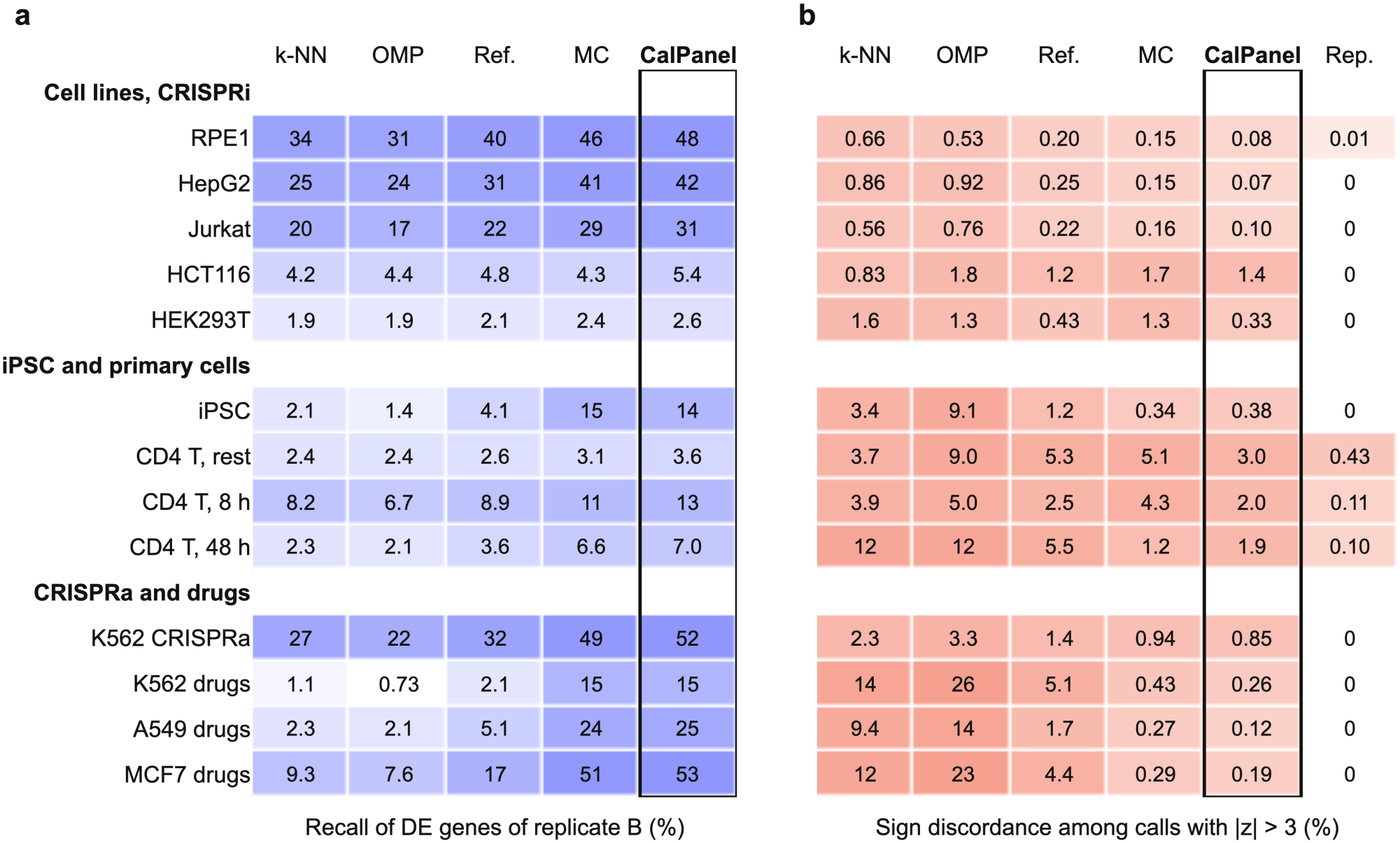
Differential expression with 100 calibration perturbations. Tiles give the value of each method in each test dataset, mean over three splits, and the colour is scaled within a panel on a logarithmic scale. (a) Recall of differentially expressed (DE) genes of replicate B (%), darker is higher. (b) Sign discordance among calls with |*z*| > 3 in replicate B (%), darker is higher, with the split-half replicate in the last column. k-NN, k-nearest-neighbour regression. OMP, orthogonal matching pursuit. Ref., reference covariance alone. MC, matrix completion. CalPanel framed. Rep., split-half replicate. CRISPRi, CRISPR interference. CRISPRa, CRISPR activation. iPSC, induced pluripotent stem cells.

### Downstream analyses on predicted profiles agree with the measured replicate

In three common downstream analyses, results on predicted profiles were compared with the same analyses on replicate B (Fig. 5). In the 5 CRISPR interference test datasets with at least 5 pairs of target genes in a shared complex of the CORUM database of mammalian protein complexes [26] in every split, the correlation between predicted profiles separated same-complex pairs from other pairs with a median area under the receiver operating characteristic curve (AUROC) of 0.85, compared with 0.83 for replicate B and 0.83 for replicate A (Fig. 5d). The predicted AUROC was within 0.02 of replicate B or above it in 5 of 5 test datasets (Supplementary Table 6). With permuted complex labels, the AUROC was 0.5.

**Figure 5.**
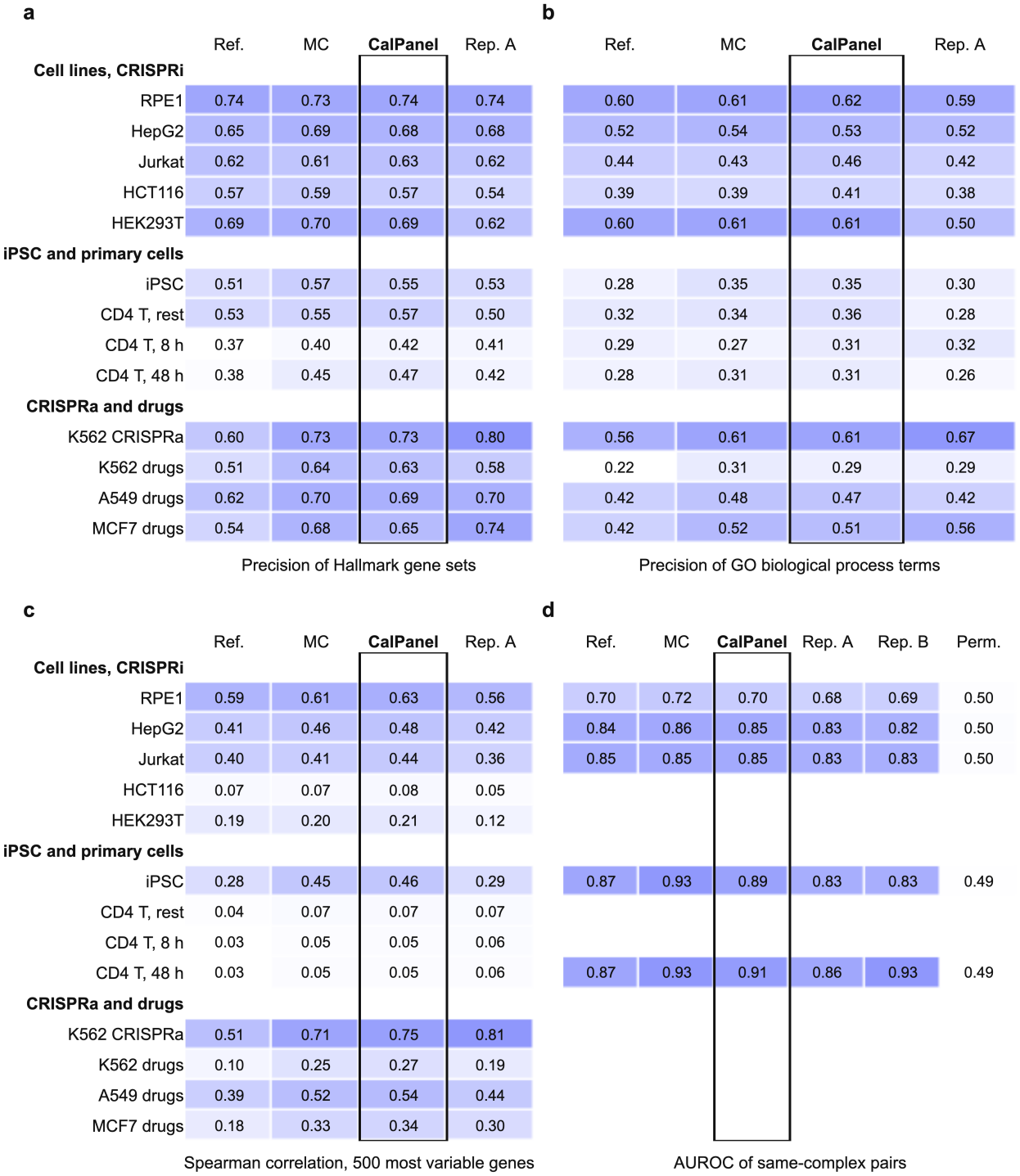
Downstream analyses with 100 calibration perturbations. Tiles give the value of each profile in each test dataset, mean over three splits, and darker is higher within a panel. (a) Precision of significant Hallmark gene sets at the number of significant gene sets of replicate B. (b) As (a) for Gene Ontology (GO) biological process terms. (c) Median Spearman correlation with replicate B of the responses of the 500 most variable genes outside the panel. (d) Area under the receiver operating characteristic curve (AUROC) for pairs of target genes in a shared complex of the CORUM database, scored by the correlation of their profiles, in test datasets with at least 5 such pairs in every split, with replicate B and permuted complex labels (Perm., mean of 20 permutations). Ref., reference covariance alone. MC, matrix completion. CalPanel framed. Rep. A and Rep. B, split-half replicates. CRISPRi, CRISPR interference. CRISPRa, CRISPR activation. iPSC, induced pluripotent stem cells.

Gene set enrichment was scored for every reproducible test perturbation with parametric gene set enrichment analysis (PAGE) [27] on the genes outside the panel, for Hallmark gene sets [28] and Gene Ontology (GO) biological process terms [29]. At the number of significant gene sets of replicate B, the precision of the predicted calls was 0.63 for Hallmark and 0.46 for GO biological process, compared with 0.62 and 0.42 for replicate A and 0.57 and 0.42 for the reference covariance alone (Fig. 5a,b). The precision of CalPanel was at least that of replicate A in 8 of 13 test datasets for Hallmark and in 9 for GO biological process. Gene sets significant (|*z*| > 3) in both the prediction and replicate B had opposite signs in 0.3% (Hallmark) and 0.0% (GO biological process) of cases. At the fixed threshold, predicted profiles yielded 2.2 (Hallmark) and 2.6 (GO biological process) times as many significant gene sets as replicate B, because prediction removes sampling noise from the profile and PAGE z-scores scale with the inverse of the profile standard deviation. Gene sets with shuffled gene labels were significant in 0.3% (Hallmark) and 0.29% (GO biological process) of perturbation and gene set pairs for predicted profiles, compared with 0.29% and 0.34% for replicate B.

The response of each of the 500 genes outside the panel with the largest variance across test perturbations in replicate B was correlated between the prediction and replicate B. The median Spearman correlation was 0.34, compared with 0.29 for replicate A and 0.19 for the reference covariance alone (Fig. 5c).

### Predicted profiles reproduce published pathway responses

Of 19 pairs of a published finding specified in advance (Table 2) and a test dataset with test perturbations, which covered 6 findings and 11 test datasets, 12 were detected in replicate B (Fig. 6a, Supplementary Table 7). CalPanel reproduced 12 of these 12, replicate A 11, the reference covariance alone 12 and matrix completion 12. The detected findings were the induction of ATF4 targets after knockdown of aminoacyl-tRNA synthetases in five cell lines [30], of p53 targets after knockdown of ribosomal proteins in RPE1 and HepG2 cells [31], of heat shock genes after HSP90 inhibition in A549 and MCF7 cells [32], of HEXIM1 after inhibition of bromodomain and extra-terminal (BET) proteins in MCF7 and K562 cells [33] and of targets of the unfolded protein response after knockdown of endoplasmic reticulum genes in K562 cells [2].

**Figure 6.**
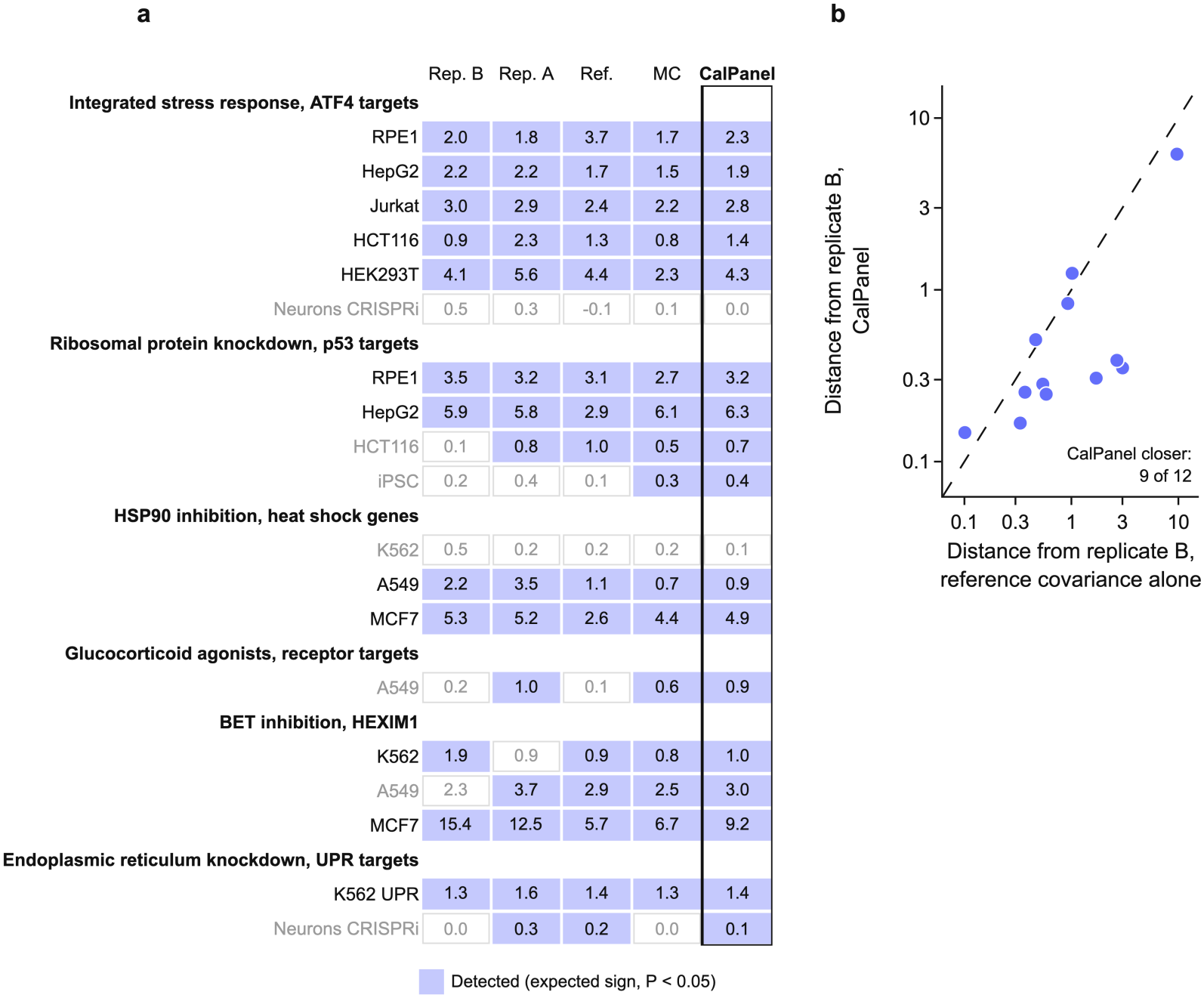
Published pathway responses on measured and predicted profiles. (a) Median over the test perturbations of a finding of the gene set score, the mean z-score of the genes of the set outside the panel, for each pair of a finding and a test dataset (rows, grouped by finding) and each profile (columns). Blue tiles, finding detected (expected sign and *P* < 0.05 against random gene sets of the same size). Grey dataset labels, finding not detected in replicate B. Rep. A and Rep. B, split-half replicates. Ref., reference covariance alone. MC, matrix completion. CalPanel framed, with 100 calibration perturbations (50 in the further test datasets with smaller calibration pools). (b) Distance of the score from replicate B for the reference covariance alone and CalPanel, in the 12 pairs of a finding and a test dataset detected in replicate B, logarithmic scales. Dashed line, equal distance. Values are means over ten splits. UPR, unfolded protein response. BET, bromodomain and extra-terminal proteins. CRISPRi, CRISPR interference. CRISPRa, CRISPR activation. iPSC, induced pluripotent stem cells.

**Table 2.**
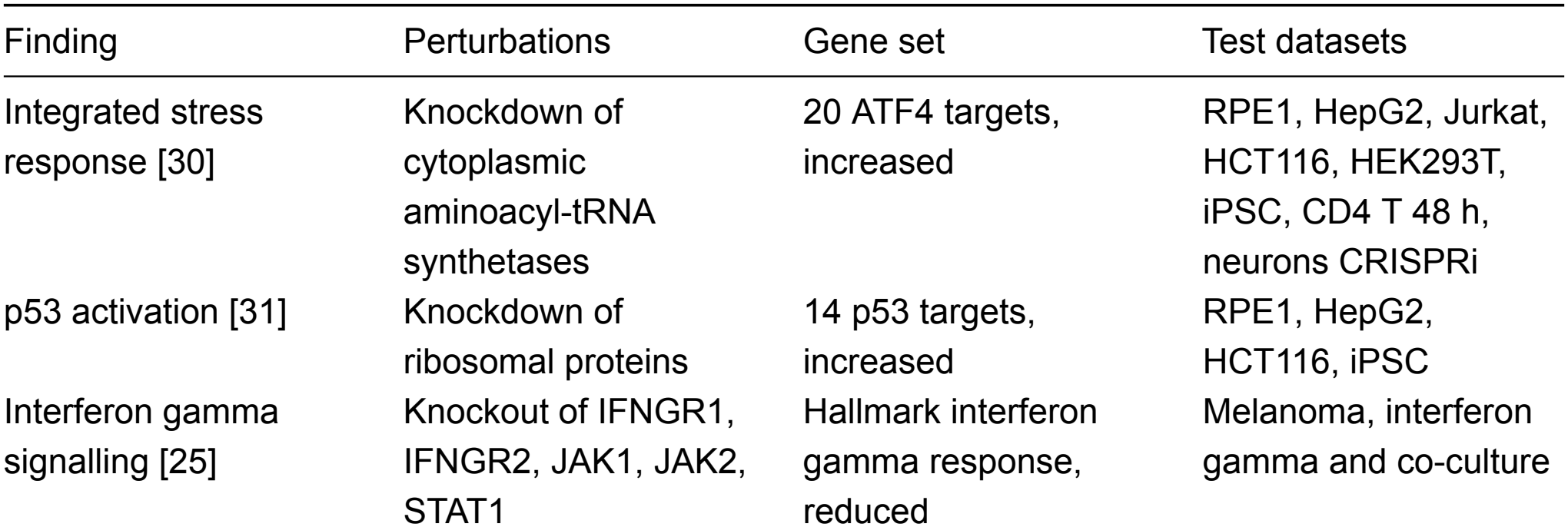
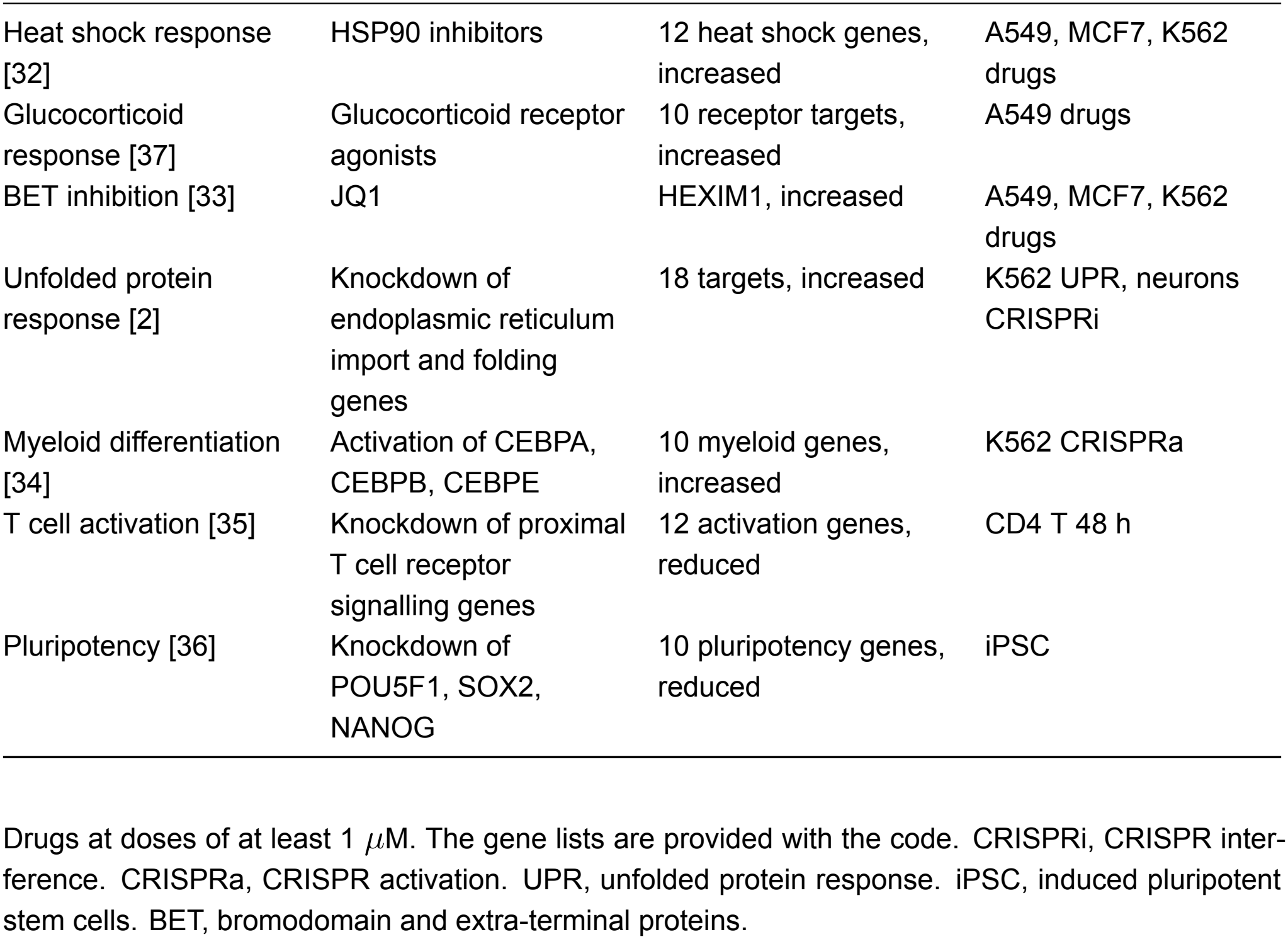
Published findings specified before the analysis.

| Finding | Perturbations | Gene set | Test datasets |
|---|---|---|---|
| Integrated stress response [30] | Knockdown of cytoplasmic aminoacyl-tRNA synthetases | 20 ATF4 targets, increased | RPE1, HepG2, Jurkat, HCT116, HEK293T, iPSC, CD4 T 48 h, neurons CRISPRi |
| p53 activation [31] | Knockdown of ribosomal proteins | 14 p53 targets, increased | RPE1, HepG2, HCT116, iPSC |
| Interferon gamma signalling [25] | Knockout of IFNGR1, IFNGR2, JAK1, JAK2, STAT1 | Hallmark interferon gamma response, reduced | Melanoma, interferon gamma and co-culture |
| Heat shock response [32] | HSP90 inhibitors | 12 heat shock genes, increased | A549, MCF7, K562 drugs |
| Glucocorticoid response [37] | Glucocorticoid receptor agonists | 10 receptor targets, increased | A549 drugs |
| BET inhibition [33] | JQ1 | HEXIM1, increased | A549, MCF7, K562 drugs |
| Unfolded protein response [2] | Knockdown of endoplasmic reticulum import and folding genes | 18 targets, increased | K562 UPR, neurons CRISPRi |
| Myeloid differentiation [34] | Activation of CEBPA, CEBPB, CEBPE | 10 myeloid genes, increased | K562 CRISPRa |
| T cell activation [35] | Knockdown of proximal T cell receptor signalling genes | 12 activation genes, reduced | CD4 T 48 h |
| Pluripotency [36] | Knockdown of POU5F1, SOX2, NANOG | 10 pluripotency genes, reduced | iPSC |

Drugs at doses of at least 1 μM. The gene lists are provided with the code. CRISPRi, CRISPR interference. CRISPRa, CRISPR activation. UPR, unfolded protein response. iPSC, induced pluripotent stem cells. BET, bromodomain and extra-terminal proteins.

The mean response of the gene set predicted by CalPanel was closer to replicate B than that of the reference covariance alone in 9 of 12 pairs (sign test, P = 0.15) (Fig. 6b). After knockdown of ribosomal proteins in HepG2 cells, the median z-score of p53 targets was 5.9 in replicate B, 6.3 for CalPanel and 2.9 for the reference covariance alone. After HSP90 inhibition in MCF7 cells, the median z-score of heat shock genes was 5.3, 4.9 and 2.6. In the 7 pairs not detected in replicate B, the finding was called for 5 by CalPanel, 4 by replicate A and 3 by the reference covariance alone. The findings on myeloid genes after activation of C/EBP factors [34], on activation genes after knockdown of T cell receptor signalling genes [35] and on pluripotency genes after knockdown of core pluripotency factors [36] had no reproducible test perturbation, and the finding on the interferon gamma response [25] was specified for the melanoma screens, which could not be evaluated. The response of glucocorticoid receptor targets to receptor agonists [37] was not detected in replicate B.

### Sequencing cost

The cost of CalPanel relative to whole-transcriptome sequencing depends on the fraction of reads on the panel genes and on the size of the calibration set (Supplementary Fig. 9). The panel genes carried 39.5% of the reads in iPSC, 18.5% in MCF7 cells and 64.4% in K562 cells with CRISPR activation, because the panel favoured highly expressed genes. A read-cost-weighted panel, selected by variance reduction per read, carried 2.4%, 2.7% and 1.9%.

In iPSC (1477 perturbations), CalPanel with the read-cost-weighted panel and 100 calibration perturbations cost 9% of whole-transcriptome sequencing and reached a replicate-normalised correlation of 0.68, and shallower sequencing at the same cost reached 0.36 (Fig. 7). In MCF7 cells (744 drug and dose combinations), the corresponding values were 16%, 0.67 and 0.45. With the standard panel, the cost in iPSC was 44% for a replicate-normalised correlation of 1.05. In K562 cells with CRISPR activation (236 perturbations), CalPanel with the read-cost-weighted panel and 100 calibration perturbations cost 44% of whole-transcriptome sequencing, most of it for the calibration set, and shallower sequencing was more accurate at every cost evaluated.

**Figure 7.**
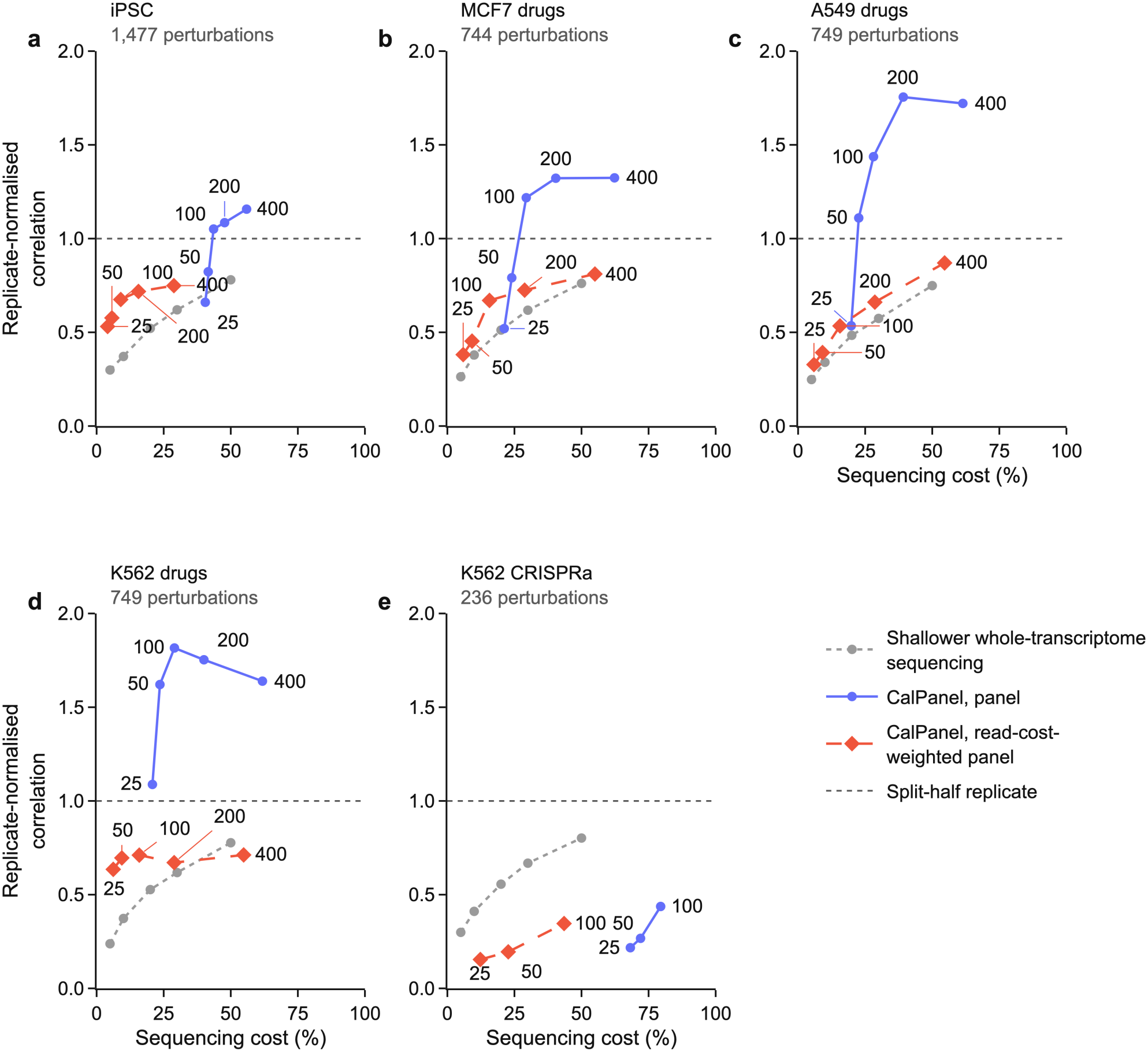
Accuracy against sequencing cost in the five test datasets with cell-level counts. (a) iPSC. (b) MCF7 cells, drugs. (c) A549 cells, drugs. (d) K562 cells, drugs. (e) K562 cells, CRISPR activation (CRISPRa). The number of perturbations of each test dataset is given under its name. Sequencing cost relative to whole-transcriptome sequencing of every perturbation at full depth. Grey circles and dotted line, shallower whole-transcriptome sequencing at 5% to 50% of the reads. Blue circles and solid line, CalPanel with the standard panel. Red diamonds and dashed line, CalPanel with the read-cost-weighted panel. Numbers next to the points, calibration set sizes. Grey dashed horizontal line, split-half replicate. Values are means over three splits. iPSC, induced pluripotent stem cells.

### Patients sampled before and after treatment take the place of perturbations

Treated patients resemble perturbations. Each patient provides a response profile, and a cohort can be profiled with a targeted readout at lower cost. CalPanel was applied to blood of 26 patients with head and neck squamous cell carcinoma who received neoadjuvant immune checkpoint blockade and were sampled before treatment and at two later time points [38]. The response of each patient, cell type (T, NK, B and myeloid cells) and later time point was the change of expression from the baseline sample of the same patient, giving 167 response profiles. Test and calibration sets were divided by patient, and no patient contributed to both. Ten splits were evaluated.

Without a calibration set, the reference covariance alone reached a replicate-normalised correlation of 0.20, k-nearest-neighbour regression 0.01 and orthogonal matching pursuit 0.05 (Fig. 8a). CalPanel reached 0.70 with a calibration set of 25 profiles, 0.87 with 50 and 1.10 with 100. Matrix completion reached 0.51, 0.70 and 1.02. Random calibration sets reached 0.95 with 50 profiles, compared with 0.87 for selected sets. Sign discordance among confident calls was 4.8% for CalPanel and 25.5% for the reference covariance alone (Fig. 8b). The PAGE z-scores of six Hallmark pathways specified in advance (interferon alpha and gamma response, TNF-alpha signalling via NF-κB, IL-2/STAT5 signalling, E2F targets and G2/M checkpoint) had the sign of replicate B in 91% of patient profiles with |*z*| > 2 in replicate B, compared with 86% for replicate A and 73% for the reference covariance alone.

**Figure 8.**
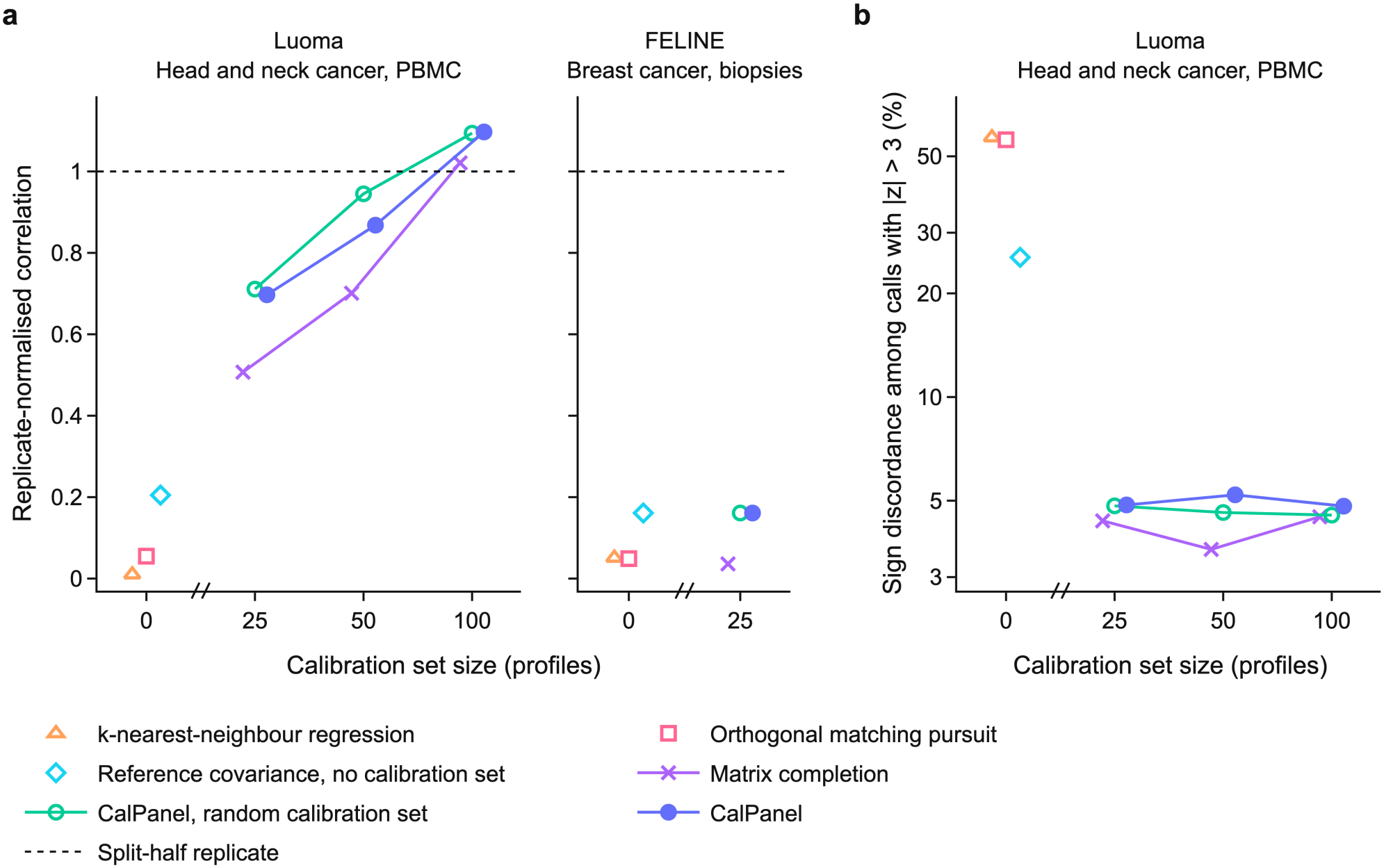
Patients sampled before and after treatment. (a) Replicate-normalised correlation by calibration set size, mean over ten splits, in the cohort of Luoma and colleagues (head and neck cancer, peripheral blood mononuclear cells, PBMC) and in the cohort of Griffiths and colleagues (FELINE trial, breast cancer, tumour biopsies). k-nearest-neighbour regression, orthogonal matching pursuit and the reference covariance alone, which use no calibration set, are shown at zero. Points at the same calibration set size are offset horizontally. A profile is the response of one patient, cell type and later time point in the cohort of Luoma and colleagues and of one biopsy in the FELINE cohort, which had too few profiles for calibration sets larger than 25. Higher values mean closer agreement with the held-out replicate, and 1 is the agreement between two replicates. Open circles, CalPanel with random calibration sets. Crosses, matrix completion. Dashed line, split-half replicate. (b) Sign discordance, the percentage of calls with the opposite sign to replicate B among calls with |*z*| > 3 in replicate B, in the cohort of Luoma and colleagues, logarithmic scale. Lower values mean fewer genes with the wrong direction.

In tumour biopsies of 24 patients with breast cancer treated with letrozole with or without ribociclib in the FELINE trial [39], 39 response profiles of whole biopsies were available, of which 11 reproducible profiles on average entered each test set. The reference covariance alone reached 0.16 and CalPanel 0.16 with a calibration set of 25 profiles (Fig. 8a).

## Discussion

Prediction from a gene panel depends on a covariance that matches the cell type of the screen. Without a calibration set, the covariance of reference datasets of other cell types reached a replicate-normalised correlation of 0.57 in the median test dataset, and methods that match panel profiles to reference perturbations reached less. Perturbations act through shared programs in every cell type [4, 5], but the variation that remains after the leading principal components are removed differs between cell types and carries the perturbation-specific response.

CalPanel estimates the missing covariance from the screen itself. The panel measured in every perturbation shows which perturbations respond in the target context, and sequencing about 100 of them across the whole transcriptome supplies the context-specific covariance, while the reference datasets serve as the shrinkage target. Cross-validation within the calibration set chooses the shrinkage intensity without any information from the test perturbations, and it indicates before the screen is completed how much the calibration set adds. Sequential experimental design has been proposed to choose perturbations that improve prediction models over several rounds [40]. In a targeted screen, the panel measurements are produced by the screen itself, and one round of selection suffices.

Every size in CalPanel was fixed by a rule set before the test datasets were analysed. The panel size followed from leave-one-dataset-out cross-validation, and the accuracy of reference-based prediction still rose beyond 800 genes. A larger panel raises the fraction of reads spent on the panel, and the cost analysis shows that this fraction, not the number of genes, determines whether CalPanel saves sequencing. A read-cost-weighted panel lowered this fraction from 39.5% to 2.4% in iPSC, with a replicate-normalised correlation of 0.68 instead of 1.05, and the choice between the two panels depends on the budget.

Low-rank matrix completion uses the same calibration set and the same panel measurements but no reference dataset. A low-rank model estimated from few complete rows has to learn every program from the calibration set. Covariance shrinkage borrows the shared programs from the reference datasets and estimates only the context-specific part. Kernel ridge regression of the residuals was at most as accurate as the ridge model in most test datasets, which indicates that the residuals did not contain structure that the panel can resolve.

Sign discordance among confident DE genes was 0.1% to 3.0%, higher than between two split-half replicates of the same cells. Prediction from reference datasets of other cell types showed higher sign discordance, which would mislead pathway interpretation. Predicted profiles do not replace measurement for single genes of interest, which should be included in the panel. In a cohort of treated patients, the calibration set corresponds to a subset of samples profiled with a whole-transcriptome assay, and the targeted readout of the remaining samples can be predicted in the same way.

Correlation with a held-out replicate does not by itself show that conclusions drawn from predicted profiles hold. In three analyses that are commonly run on perturbation screens, membership of protein complexes, gene set enrichment and the responses of individual variable genes, the agreement of predicted profiles with replicate B was comparable to that of replicate A (complex AUROC 0.85 and 0.83, Hallmark precision 0.63 and 0.62), and the direction of pre-specified pathway changes in treated patients was preserved. A measured replicate carries the sampling noise of its cells. The prediction pools the panel genes through the covariance and carries less of this noise. The same property raises test statistics computed on predicted profiles. Predicted profiles support the ranking of perturbations and gene sets, and significance thresholds on them require calibration against measured profiles.

Published pathway responses specified in advance were detected from the panel by CalPanel whenever they were detected in the held-out replicate, but also by the reference covariance alone. The integrated stress response, p53 activation, the heat shock response and the unfolded protein response are conserved programs that are present in the reference datasets, and their direction is predicted from the covariance of other cell types. The calibration set changed the predicted magnitude of these responses, which was closer to the held-out replicate in most pairs, and the direction-level test does not resolve this difference. Responses specific to the target cell type, such as myeloid differentiation after C/EBP activation or T cell activation programs, had no reproducible test perturbation in these screens and remain to be tested.

This study has limitations. Calibration sets were drawn from completed screens, and calibration and test cells therefore share a batch, and the panel was taken from the whole-transcriptome measurement rather than from a targeted assay. A calibration set sequenced separately from the targeted screen may differ in batch, and a targeted assay may differ from the whole-transcriptome readout in capture efficiency and background. The cost model counts reads only and assumes that the reads of a targeted assay fall on the panel genes. Binomial thinning removes molecules in proportion to depth and does not model the saturation of molecule counts at high depth. Perturbations with at least 50 cells were analysed, and the CD4 T cell screen was analysed as pseudobulk counts with split-half replicates formed by donors. The second patient cohort comprised 39 profiles of whole biopsies, of which 11 reproducible profiles entered each test set on average. Profiles were averaged over cells, and heterogeneity of the response between cells was not addressed. The further test datasets contained 8 to 20 reproducible test perturbations per split, and in neurons CalPanel was less accurate than matrix completion in one screen and than random calibration sets in the other. Screens in which few perturbations change the transcriptome, such as the melanoma knockout screens, provide too few reproducible test perturbations for this evaluation. Test statistics computed on predicted profiles, such as gene set z-scores, exceed those of measured profiles because the prediction carries less sampling noise, and significance calls on predicted profiles require ranking or a threshold calibrated on the calibration set.

A targeted perturbation screen in a cell type without a reference dataset predicts the transcriptome-wide response when a calibration set of about 100 perturbations with the largest panel response is sequenced across the whole transcriptome and its covariance is shrunk toward reference datasets of other cell types. CalPanel was more accurate than the reference covariance alone, k-nearest-neighbour regression, orthogonal matching pursuit and matrix completion, cost less than whole-transcriptome sequencing at equal accuracy in large screens, and applies to cohorts of treated patients.

## Methods

### Ethics

This study analysed only de-identified, publicly available data from published studies, whose protocols were approved by the responsible ethics committees with informed consent of the participants. The patient cohorts came from the clinical trials registered as NCT02919683 (Luoma and colleagues) and NCT02712723 (FELINE). No additional ethics approval was required.

### Reference and test datasets

The reference datasets were the genome-wide CRISPR interference screen of K562 cells (9,866 perturbations, 7,094 genes) [4, 41], the essential-gene screens of RPE1 [4], HepG2 and Jurkat cells [5, 42] (2,392 to 2,393 perturbations) and the genome-wide screens of HCT116 and HEK293T cells [6, 43] (17,762 and 17,999 perturbations). For every perturbation of a reference dataset, counts per 10,000 unique molecular identifiers (UMIs) were averaged over the cells of the perturbation and over the control cells. The null variance of a gene per cell was estimated from the differences between two halves of the cells of each perturbation, formed by alternate assignment, as the median over perturbations of the squared difference divided by the sum of the inverse half sizes, divided by the median of a chi-squared distribution with one degree of freedom. The z-score of a gene was the difference between the two means divided by the standard error implied by this variance and the numbers of perturbed and control cells, and the five reference datasets other than K562 were restricted to their 6,414 common genes. The test datasets comprised the RPE1, HepG2, Jurkat, HCT116 and HEK293T screens, the CRISPR activation screen of K562 cells [20] and the sci-Plex 3 drug screens [21] from scPerturb [44], the genome-wide sublibrary of the KOLF2.1J iPSC screen [18, 45] and the CD4 T cell screen as pseudobulk counts by guide, donor and condition [19, 46]. The further test datasets were the CRISPR interference screen of the unfolded protein response in K562 cells [2], the CRISPR interference and activation screens of iPSC-derived neurons [24] and the CRISPR knockout screens of melanoma cells [25] from scPerturb [44], and the chromatin and metabolism sublibraries of the KOLF2.1J iPSC screen [18, 45]. The reference dataset of the same cell type as a test dataset was excluded from panel selection, from the model and from all comparators, which removed the K562 reference dataset for the K562 CRISPR activation, K562 drug and K562 unfolded protein response test datasets.

Genes were restricted to the 7,094 genes of the K562 reference dataset (Supplementary Fig. 1). In each test dataset, cells with more than 500 UMIs were kept, and the cells of each perturbation with at least 50 cells were divided into split-half replicates by alternate assignment, within channel for the iPSC dataset and within batch for the neuron datasets. In the neuron datasets, only cells with a single guide were kept. Counts were scaled to 10,000 UMIs per cell and averaged per perturbation and replicate. The z-score of a gene was the difference between the replicate mean and the mean of control cells divided by its standard error, with the variance pooled over control cells and the two replicates of all perturbations. In the CD4 T cell screen, pseudobulk counts by guide, donor and condition were used. A guide and donor sample with more than 200 cells and more than four times the median cell number of the same guide in the other donors was removed as an expanded clone, samples flagged by the authors as unsuitable for differential expression were removed, and each sample was weighted by at most 150 cells. The replicates were donors 1 and 2 and donors 3 and 4, a perturbation required at least 10 cells per donor and 25 cells per replicate, and the control profile was subtracted within donor. The noise variance of a gene was computed from the squared differences between replicates over perturbations, each scaled by the inverse cell numbers, as the larger of their median divided by the median of a chi-squared distribution with one degree of freedom and the mean of their lowest 99%, and genes with a mean control expression below 0.05 counts per 10,000 were removed. Drugs at each dose were treated as perturbations. A perturbation was reproducible when the correlation between its two replicates across the evaluation genes was at least 0.2. At most 2,500 perturbations per test dataset were analysed.

### Patient cohorts

The peripheral blood mononuclear cell (PBMC) single-cell data of the study of Luoma and colleagues [38, 47] comprised 12 libraries multiplexed by patient and a cell table with patient, time point and cell type. Cells were grouped by patient, cell type and time point and divided into split-half replicates by alternate assignment. For each replicate, the expression of a gene was the logarithm of counts per 10,000 UMIs plus 0.01, and the response was the difference between a later time point and the pre-treatment sample of the same patient and cell type, replicate by replicate. Genes with a mean of at least 0.05 counts per 10,000 UMIs in the pre-treatment samples were kept, and each gene was divided by its noise standard deviation, estimated from the difference between replicates across profiles. Groups with at least 20 cells per replicate at both time points were analysed. The FELINE data [39, 48] were processed in the same way, with all cells of a biopsy as one group and the screening biopsy as baseline.

### Panel selection

The panel of each test dataset was selected by greedy minimum mean squared error sensor selection [49] over the reference datasets of cell types other than the target, among the genes measured in the test dataset (Supplementary Fig. 2). For reference dataset *r* with second-moment matrix 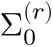 of the perturbation profiles minus the unit noise variance and conditional covariance Σ^(^*^r^*^)^ given the genes already selected, the variance reduction of candidate gene *j* was

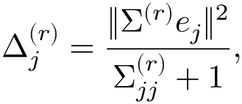

where the 1 is the unit noise variance of a z-score. The gene with the largest 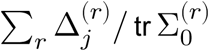 was added, every conditional covariance was updated, and the step was repeated. In the read-cost-weighted panel, the summed variance reduction of gene *j* was divided by *w_j_* + 1/*G*, where *w_j_* is the mean fraction of the reads of gene *j* in the control cells of the test dataset and *G* the number of genes measured.

### Panel size

The five reference datasets with split-half replicates (RPE1, HepG2, Jurkat, HCT116 and HEK293T) were held out in turn (Supplementary Fig. 3). Panels were selected on the other reference datasets, including K562, among the genes measured in the held-out dataset, and the held-out dataset was predicted from panels of 25, 50, 75, 100, 150, 200, 250, 300, 400, 500, 600, 700, 800, 1,000, 1,200 and 1,500 genes with the average covariance of the other reference datasets and *α* = 0.1 (below). All sizes were scored on the genes outside the largest panel. With *m_k_* the mean replicate-normalised correlation over the five folds at size *k* and *s_k_* its standard error, the panel size was the smallest *k* with 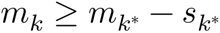, where *k*^∗^ maximises *m_k_* [50, 51].

### Splits and evaluation

For each of three splits (ten for patients), 30% of the target genes (drugs, patients) were assigned to the test set, and every perturbation whose targets all belonged to the test set was a test perturbation (Supplementary Fig. 8). Combinations of the CRISPR activation screen were assigned by gene, and test and calibration perturbations shared no gene. The candidates for the calibration set were the perturbations whose targets were all outside the test set. Reproducible test perturbations were evaluated, and splits with fewer than 5 such perturbations were skipped. The further test datasets were evaluated in three splits with a calibration set of 100 perturbations, or 50 when fewer than 100 candidates were available, and compared with the same comparators.

The evaluation genes were the genes outside the panel of the test dataset. The top 10 principal components were the top right singular vectors of the replicate A profiles of all perturbations over all genes, restricted to the evaluation genes and orthonormalised. They were projected out of the predicted profile and of replicate B, and the residual correlation of a test perturbation was the Pearson correlation of the two residuals. The replicate-normalised correlation of a test perturbation was its residual correlation divided by the residual correlation between its replicates A and B. A value of 1 means that the prediction agrees with replicate B as well as replicate A does, and values above 1 occur because the prediction does not carry the sampling noise of replicate A. The median over the reproducible test perturbations was computed per split and averaged over splits.

### Calibration set and model

The calibration set comprised the *n* candidate perturbations with the largest panel response magnitude, the sum of squared panel z-scores in replicate A (Supplementary Fig. 5). Calibration set sizes of 25, 50, 100, 200 and 400 were evaluated when enough candidates were available. The whole-transcriptome profile of each calibration perturbation was the sum of its two replicates divided by 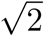. With *P* the second-moment matrix of the calibration profiles, referred to as their covariance, and *B* that of a reference dataset scaled to a mean diagonal of 1, the shrinkage estimate was

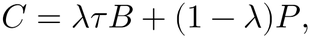

where *τ* is the mean squared entry of the calibration profiles and *λ* the shrinkage intensity [52] (Supplementary Fig. 6). The predicted profile of a test perturbation with panel profile *x_S_* was the ridge regression estimate

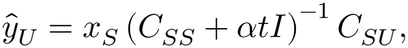

where *S* denotes the panel genes, *U* the other genes and *t* the mean diagonal of *C_SS_* [53]. The shrinkage intensity *λ* ∈ {0, 0.1, 0.3, 0.5, 0.7, 0.9, 1}, the penalty *α* ∈ {0.1, 0.3, 1, 3} and the reference dataset (each reference dataset of another cell type or their average) were chosen by five-fold cross-validation within the calibration set, with folds by target gene, as the setting with the highest sum of residual correlations of the held-out calibration perturbations. The chosen setting was refitted on the whole calibration set.

### Comparators

The comparators are shown in Supplementary Fig. 7. k-nearest-neighbour regression, orthogonal matching pursuit and the reference covariance alone used the panel of CalPanel. k-nearest-neighbour regression [22] averaged the profiles of the 20 reference perturbations with the highest Pearson correlation of panel profiles, weighted by the correlation with negative values set to zero. Orthogonal matching pursuit [15, 23] selected 10 reference perturbations to fit the centred panel profile of the test perturbation from reference panel profiles scaled to unit norm and applied the fitted coefficients to their profiles on the evaluation genes. The reference covariance alone was the ridge regression above with λ=1, the average covariance of the reference datasets of other cell types and α=0.1. These comparators pooled the reference datasets of cell types other than the target and used no calibration set.

Low-rank matrix completion by soft-thresholded singular value decomposition [16] was applied to the matrix of the whole-transcriptome calibration profiles and the panel profiles of the test perturbations, with a rank limit of 100 and the penalty chosen on one fifth of the complete rows, whose genes outside the panel were masked, from five values between 0.2 and 0.0125 of the largest singular value. In a second version, 150 perturbations of each reference dataset, taken at even intervals and scaled to the mean squared entry of the calibration profiles, were added as complete rows. Kernel ridge regression with a Gaussian kernel of median bandwidth was fitted to the out-of-fold residuals of the ridge model in the calibration set, with the penalty, including no correction, chosen by five-fold cross-validation. Matrix completion and kernel ridge regression were evaluated with selected calibration sets of 25, 50 and 100 perturbations.

Alternative selections of the calibration set were a random order, the response magnitude of the target gene in the K562 reference dataset and a greedy choice of panel profiles with large response magnitude and low mutual similarity. Alternative models fixed the reference dataset to K562, fixed λ to 1 (reference covariance only) or 0 (calibration-set covariance only), restricted the reference to the average, or weighted each calibration perturbation by the median mean squared entry of the calibration profiles divided by its own, capped at 1. In the K562 test datasets, from which the K562 reference dataset was excluded, models with a fixed reference used the RPE1 reference dataset, and selection by the response of the target gene in the K562 reference dataset applies to genetic perturbations only.

For the leave-one-test-dataset-out analysis, each of the 32 combinations of selection and model was ranked within each test dataset at 100 calibration perturbations, and the combination with the best mean rank over the other test datasets was applied to the left-out one. In a control analysis, every perturbation of a test target was removed from all reference datasets before the covariances were computed.

### Differential expression

For each test perturbation, the number *n* of evaluation genes with |*z*| > 4 in replicate A defined the number of calls, and the *n* genes with the largest absolute predicted values were called. Recall was the fraction of genes with |*z*| > 4 in replicate B that were called with the same sign. Sign discordance was the fraction of calls with the opposite sign among calls with |*z*| > 3 in replicate B, and lower values mean fewer genes predicted in the wrong direction. The split-half sign discordance was the same fraction for the genes with |*z*| > 4 in replicate A, compared with replicate B.

### Downstream analyses

Downstream analyses used the predicted profiles of CalPanel with 100 calibration perturbations, of the reference covariance alone and of matrix completion, together with replicates A and B, on the genes outside the panel. Gene set libraries were obtained from Enrichr [54]. Complex membership was taken from CORUM [26], keeping complexes of 2 to 50 subunits. For test perturbations of single target genes in at least one complex, every pair of distinct target genes was labelled as sharing a complex or not, and the Pearson correlation of the two profiles was the score for the AUROC. In the negative control, complex memberships were permuted among the target genes 20 times. Gene sets of MSigDB Hallmark [28] and GO biological process [29] were restricted to the genes outside the panel and kept with 15 to 500 genes. The PAGE z-score of a gene set was the difference between the mean of its genes and the mean of the profile, multiplied by the square root of the set size and divided by the standard deviation of the profile [27]. Precision at matched calls was the fraction of the *m* pairs of perturbation and gene set with the largest absolute predicted z-scores that had |*z*| > 3 with the same sign in replicate B, where *m* is the number of such pairs in replicate B. In the negative control, gene labels were permuted once per test dataset and the gene sets of the same sizes were scored. In the patient cohort, six Hallmark pathways were specified before the analysis. Only reproducible test perturbations were scored, and a split entered the complex analysis with at least 10 such perturbations whose target genes were in a complex. Test datasets entered the complex analysis if every split contained at least 5 pairs of target genes in a shared complex.

### Published findings

Ten findings were taken from earlier studies and specified before the analysis, each as a set of perturbations, a gene set of 1 to 20 genes or a Hallmark gene set, the expected sign of the mean response and the test datasets in which it applies (Table 2). Drugs entered at doses of at least 1 μM. Predicted profiles of CalPanel with 100 calibration perturbations (50 in the further test datasets with smaller calibration pools), of the reference covariance alone and of matrix completion were computed in ten splits. For every test perturbation of a finding, the score was the mean z-score over the genes of the set outside the panel, excluding the targets of the perturbation, averaged over the splits in which the perturbation was a test perturbation. Scores were computed for each method and for replicates A and B. The score of a finding in a test dataset was the median over its test perturbations. In the null distribution, 2,000 random gene sets of the same size were drawn independently from the evaluation genes and scored on the same perturbations, and the one-sided P value in the expected direction was the number of random sets with a median at least as extreme plus 1, divided by 2,001. A finding was detected in a profile when its median score had the expected sign and *P* < 0.05, and detection in replicate B served as the reference.

### Sequencing cost

For a test dataset with *N* perturbations, a calibration set of *n* and a panel whose genes carry a fraction *f* of the reads in control cells, the cost relative to whole-transcriptome sequencing of every perturbation at the same depth was *f*(1 – *n*/*N*) + *n*/*N* (Supplementary Fig. 9). Shallower sequencing was simulated in the test datasets with cell-level counts (K562 CRISPR activation, the three drug screens and iPSC) by binomial thinning, keeping each count of every cell with probability *p* ∈ {0.05, 0.1, 0.2, 0.3, 0.5}, recomputing the z-scores of replicate A from the thinned counts and scoring them against the full-depth replicate B. Values between thinning levels were interpolated linearly. In the same test datasets, the accuracy and cost were also computed with read-cost-weighted panels of 800 genes.

### Statistics and reproducibility

The unit of comparison between methods was the test dataset (*n* = 13). The value of a test dataset was the mean over three splits (ten for the patient cohorts) of the median over its reproducible test perturbations, and split-half replicates were formed within each perturbation by alternate assignment of cells (by donor for the CD4 T cell screen). The replicate-normalised correlations of CalPanel with 100 calibration perturbations and of each comparator were compared with the two-sided exact sign test at a significance level of 0.05. P values of the 5 sign tests of CalPanel against k-nearest-neighbour regression, orthogonal matching pursuit, the reference covariance alone, matrix completion and 100 random calibration perturbations in the 13 test datasets were adjusted by the method of Holm, and the largest adjusted P value was 0.0012. The sign tests over all test datasets and over the published findings are reported without adjustment. Effect sizes are the median paired difference over test datasets with a distribution-free 95% confidence interval from the order statistics of the binomial distribution. The three CD4 T cell test datasets share donors, and the three drug test datasets share one experiment. Test datasets are therefore not fully independent. Thresholds on cells per perturbation and molecules per cell were the same in every test dataset with cell-level counts, the split-half reproducibility threshold was the same in all test datasets, and the panel size and calibration set size were fixed before the test datasets were analysed.

## Use of a large language model

A large language model (Claude, Anthropic) was used under the direction of the authors to write analysis and plotting code and to draft and revise the text. The authors checked all analyses, numbers and references and take responsibility for the content.

## Data availability

All data are public. The K562 and RPE1 screens are available from Figshare+ [41], the HepG2 and Jurkat screens in the Gene Expression Omnibus under accession GSE264667 [42], the X-Atlas/Orion HCT116 and HEK293T screens from Hugging Face [43], the K562 CRISPR activation, sci-Plex 3, K562 unfolded protein response, iPSC-derived neuron and melanoma screens from scPerturb [44], the KOLF2.1J screens from Figshare+ [45], the CD4 T cell screen from the data release of Zhu and colleagues [46], the PBMC data of Luoma and colleagues under accession GSE200996 [47] and the FELINE data under accession GSE158724 [48]. Gene set libraries (CORUM, MSigDB Hallmark 2020 and GO Biological Process 2023) were obtained from Enrichr [54] and are provided with the code. The result tables and the source data of every figure are provided with the code [55]. No new experimental data were generated.

## Code availability

The code that reproduces every result, table and figure of this study from the public data is available in the perturb-impute repository (https://github.com/huulocmedvnu/perturb-impute) under the MIT license, and version 0.3.2 is archived at Zenodo (https://doi.org/10.5281/zenodo.25003226) [55]. It is written in Rust (version 1.99) with Python 3.12, plotly and kaleido for the figures.

## Acknowledgements

This study received no funding.

## Author contributions

THLT conceived and designed the study, wrote the software, performed the analyses, interpreted the results and wrote the manuscript. VTL interpreted the results from a clinical perspective and reviewed and edited the manuscript. CKN searched the literature and data sources and reviewed and edited the manuscript. TVN contributed to the statistical methodology, checked the analyses and revised the manuscript. DDT advised on the framing and presentation of the results and reviewed and edited the manuscript. All authors read and approved the final manuscript.

