## Supplementary Information for "Predicting transcriptome-wide responses to genetic and chemical perturbations from a small gene panel"

* Corresponding author: Thai Huu Loc Tran, tranthaihuuloc2@gmail.com, ORCID 0009-0009-1810-010X

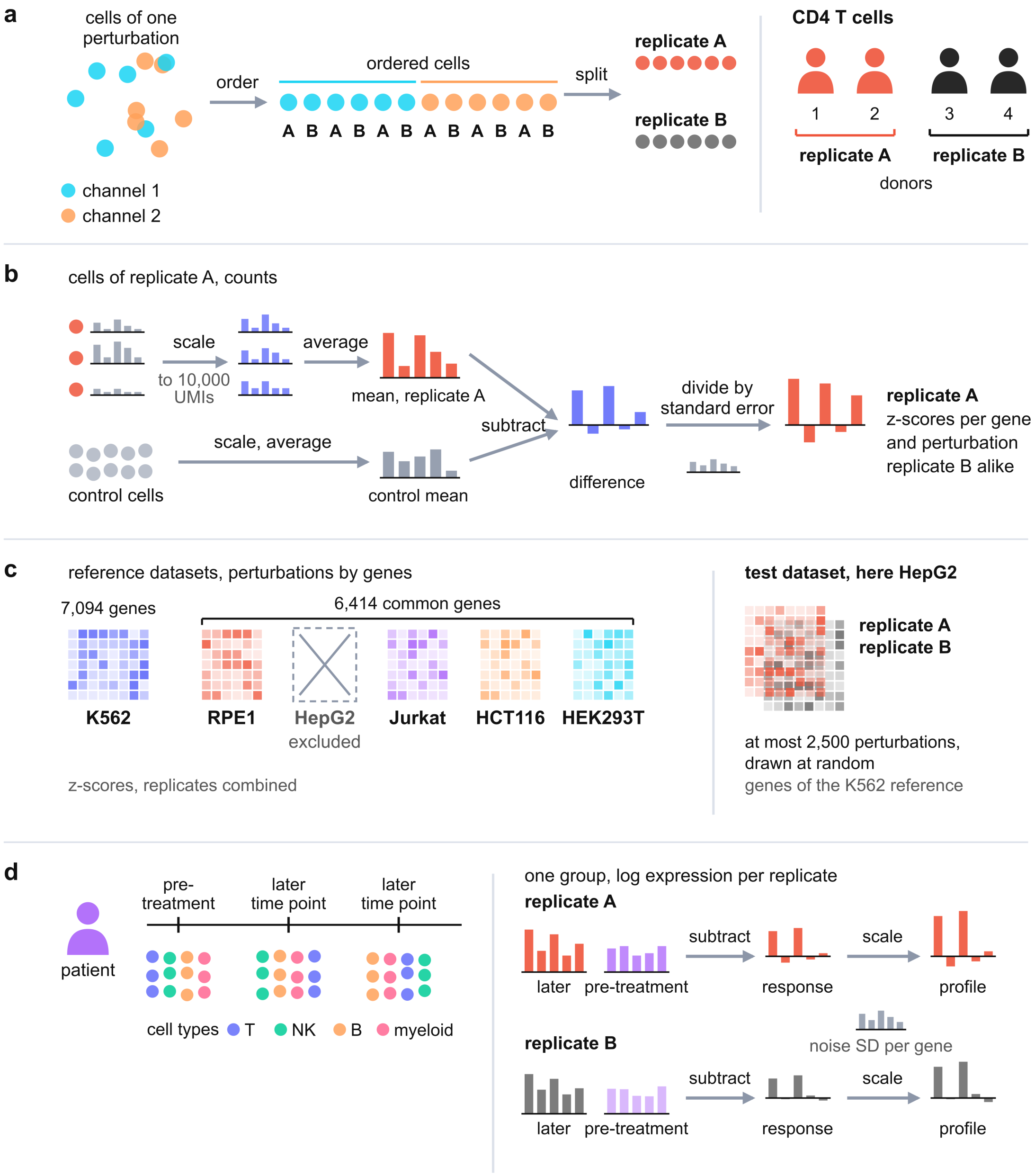

a
cells of one perturbation
order
ordered cells
A B A B A B A B A B A B
split
replicate A
replicate B
channel 1
channel 2
CD4 T cells
1
2
3
4
replicate A
replicate B
donors
b
cells of replicate A, counts
scale
to 10,000 UMIs
average
mean, replicate A
control cells
scale, average
control mean
subtract
difference
divide by standard error
replicate A
z-scores per gene and perturbation
replicate B alike
c
reference datasets, perturbations by genes
7,094 genes
6,414 common genes
K562
RPE1
HepG2
excluded
Jurkat
HCT116
HEK293T
z-scores, replicates combined
test dataset, here HepG2
replicate A
replicate B
at most 2,500 perturbations, drawn at random
genes of the K562 reference
d
patient
pre-treatment
later time point
later time point
cell types
T
NK
B
myeloid
one group, log expression per replicate
replicate A
later
pre-treatment
subtract
response
scale
profile
noise SD per gene
replicate B
later
pre-treatment
subtract
response
scale
profile

**Supplementary Figure 1.** Response profiles. (a) The cells of each perturbation are divided into split-half replicates A and B. (b) Counts of each cell are scaled to 10,000 UMIs, averaged per perturbation and replicate and expressed as z-scores against control cells. (c) Reference datasets and test datasets as perturbation by gene matrices, with the reference dataset of the same cell type as the test dataset excluded. (d) Patient cohorts: the response of a patient and cell type is the change from the pre-treatment sample, replicate by replicate. UMI, unique molecular identifier.

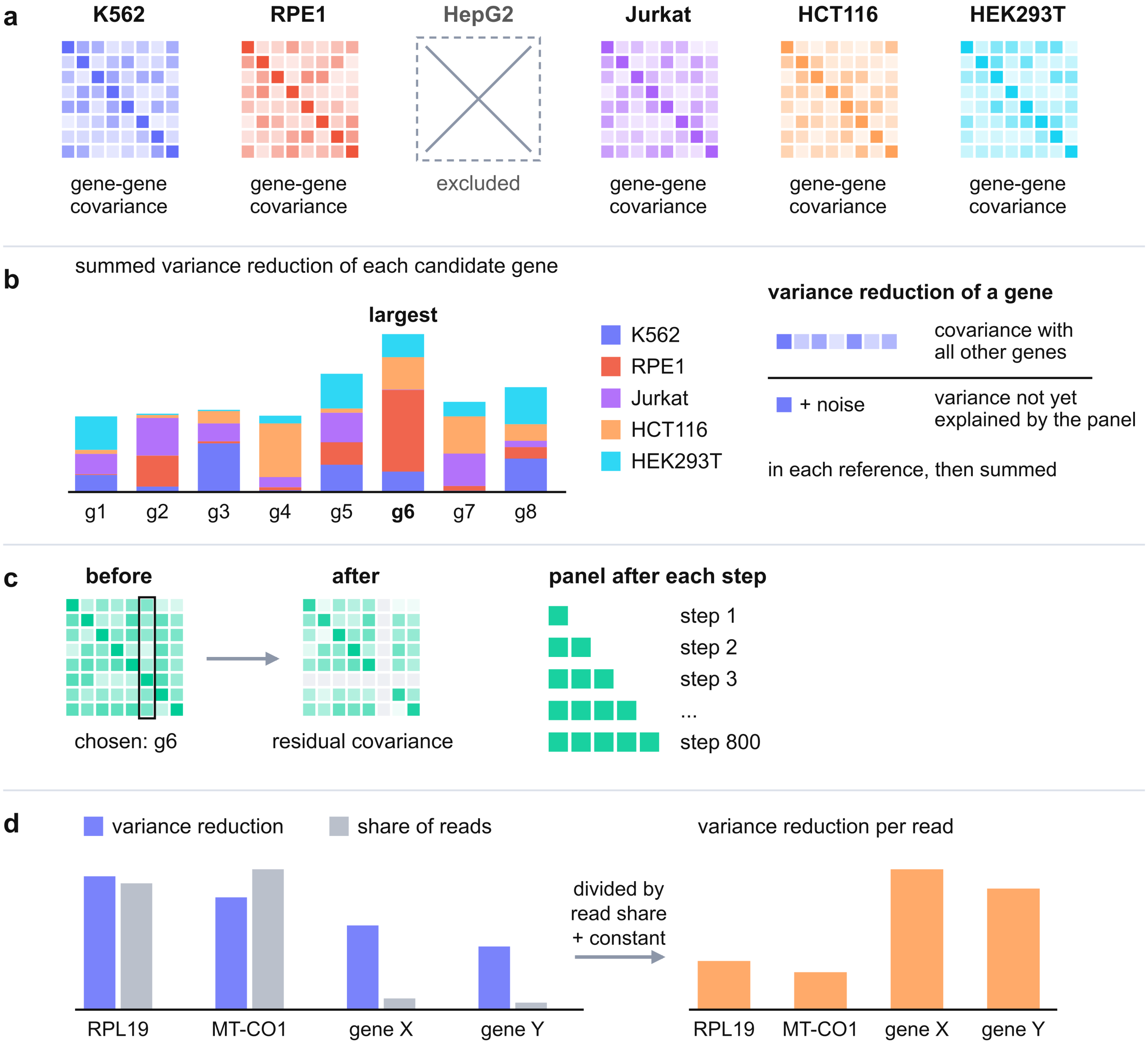

a
K562
gene-gene covariance
RPE1
gene-gene covariance
HepG2
excluded
Jurkat
gene-gene covariance
HCT116
gene-gene covariance
HEK293T
gene-gene covariance
b
summed variance reduction of each candidate gene
largest
g1
g2
g3
g4
g5
g6
g7
g8
K562
RPE1
Jurkat
HCT116
HEK293T
variance reduction of a gene
covariance with all other genes
+ noise
variance not yet explained by the panel
in each reference, then summed
c
before
chosen: g6
after
residual covariance
panel after each step
step 1
step 2
step 3
...
step 800
d
variance reduction
share of reads
RPL19
MT-CO1
gene X
gene Y
divided by read share + constant
variance reduction per read
RPL19
MT-CO1
gene X
gene Y

**Supplementary Figure 2.** Panel selection. (a) Covariance of the reference datasets, with the reference dataset of the same cell type as the test dataset excluded. (b) Variance reduction of each candidate gene in each reference dataset, scaled by the total variance of that reference dataset and summed. (c) The gene with the largest summed variance reduction is added, the conditional covariance of every reference dataset is updated, and the step is repeated. (d) In the read-cost-weighted panel, the variance reduction is divided by the fraction of the reads of the gene in control cells plus a constant. Marks are schematic.

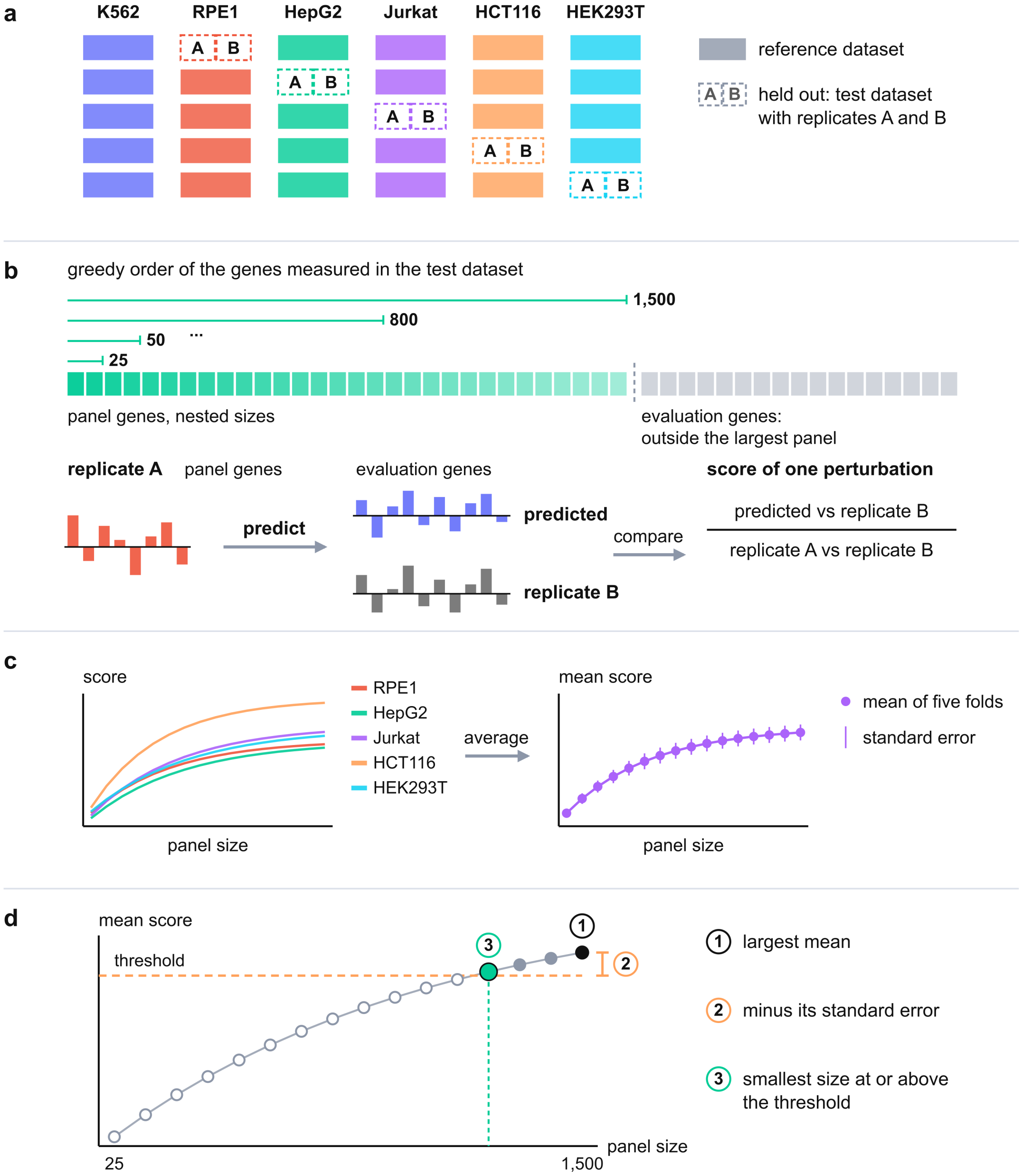

a
K562
RPE1
HepG2
Jurkat
HCT116
HEK293T
A B
A B
A B
A B
A B
reference dataset
A B
held out: test dataset with replicates A and B
b
greedy order of the genes measured in the test dataset
1,500
800
50
...
25
panel genes, nested sizes
evaluation genes: outside the largest panel
replicate A
panel genes
predict
evaluation genes
predicted
replicate B
compare
score of one perturbation
predicted vs replicate B
replicate A vs replicate B
c
score
panel size
RPE1
HepG2
Jurkat
HCT116
HEK293T
average
mean score
panel size
mean of five folds
standard error
d
mean score
threshold
3
1
2
25
1,500
panel size
1 largest mean
2 minus its standard error
3 smallest size at or above the threshold

**Supplementary Figure 3.** Selection of the panel size. (a) Leave-one-dataset-out cross-validation: each reference dataset with split-half replicates is held out in turn and takes the place of the test dataset. (b) Panels of 16 sizes from one greedy order predict the held-out dataset, scored on the genes outside the largest panel. (c) Mean and standard error over the five held-out datasets. (d) One-standard-error rule: the smallest size whose mean lies within one standard error of the largest mean.

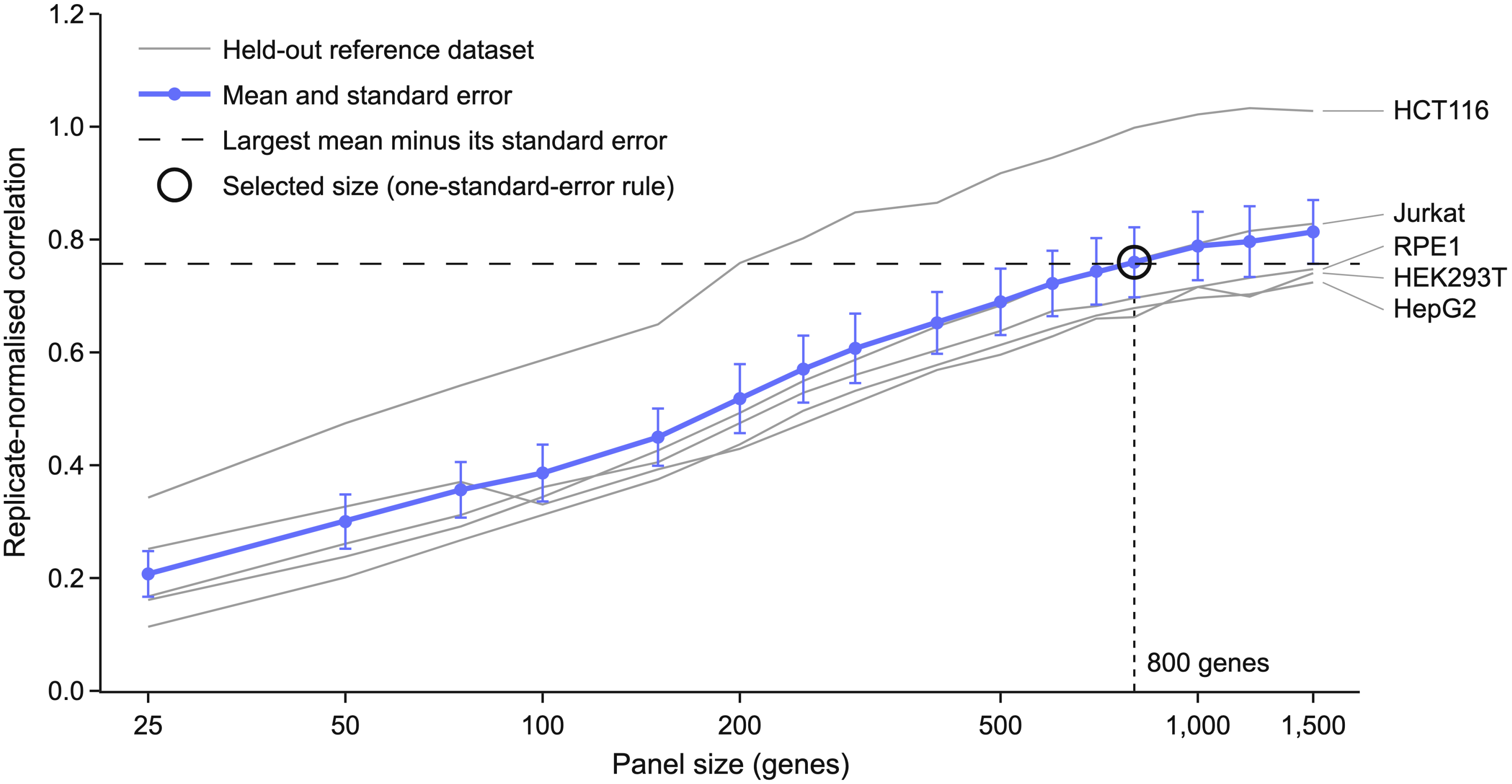


**Supplementary Figure 4.** Panel size. Mean replicate-normalised correlation over the five held-out reference datasets ($n = 5$) by panel size, with standard errors. Thin grey lines, single held-out reference datasets. Dashed line, largest mean minus its standard error. Dotted line, size selected by the one-standard-error rule.

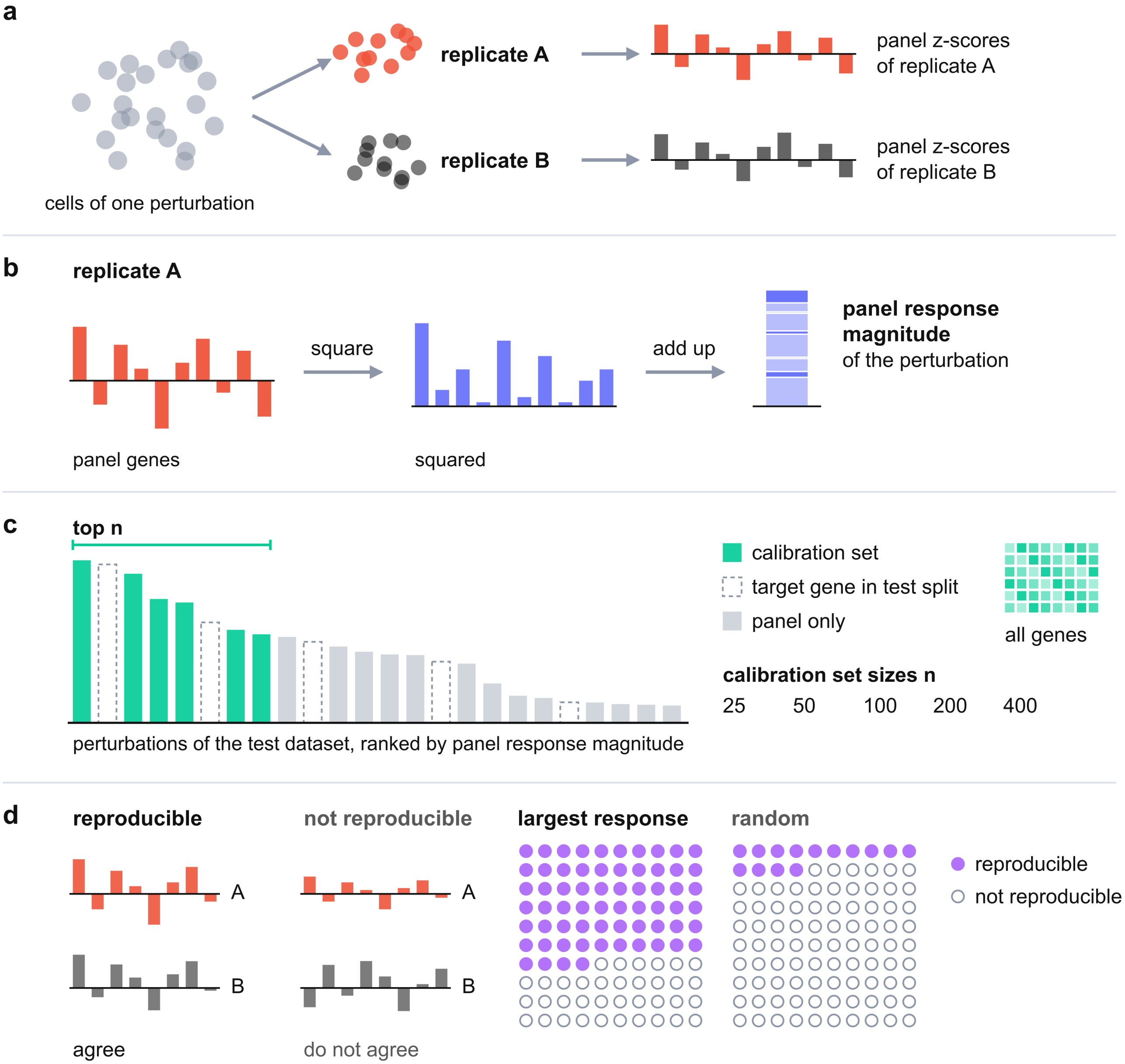

a
cells of one perturbation
replicate A
panel z-scores of replicate A
replicate B
panel z-scores of replicate B
b
replicate A
panel genes
square
squared
add up
panel response magnitude of the perturbation
c
top n
perturbations of the test dataset, ranked by panel response magnitude
calibration set
target gene in test split
panel only
all genes
calibration set sizes n
25 50 100 200 400
d
reproducible
A
B
agree
not reproducible
A
B
do not agree
largest response
random
reproducible
not reproducible

**Supplementary Figure 5.** Selection of the calibration set. (a) The cells of each perturbation are divided into split-half replicates A and B. (b) Panel response magnitude is the sum of squared panel z-scores of replicate A. (c) Perturbations outside the test split are ranked by panel response magnitude, and the top $n$ form the calibration set. (d) Reproducible perturbations, with a correlation of 0.2 or more between replicates, among 100 selected and 100 random calibration perturbations, median over test datasets.

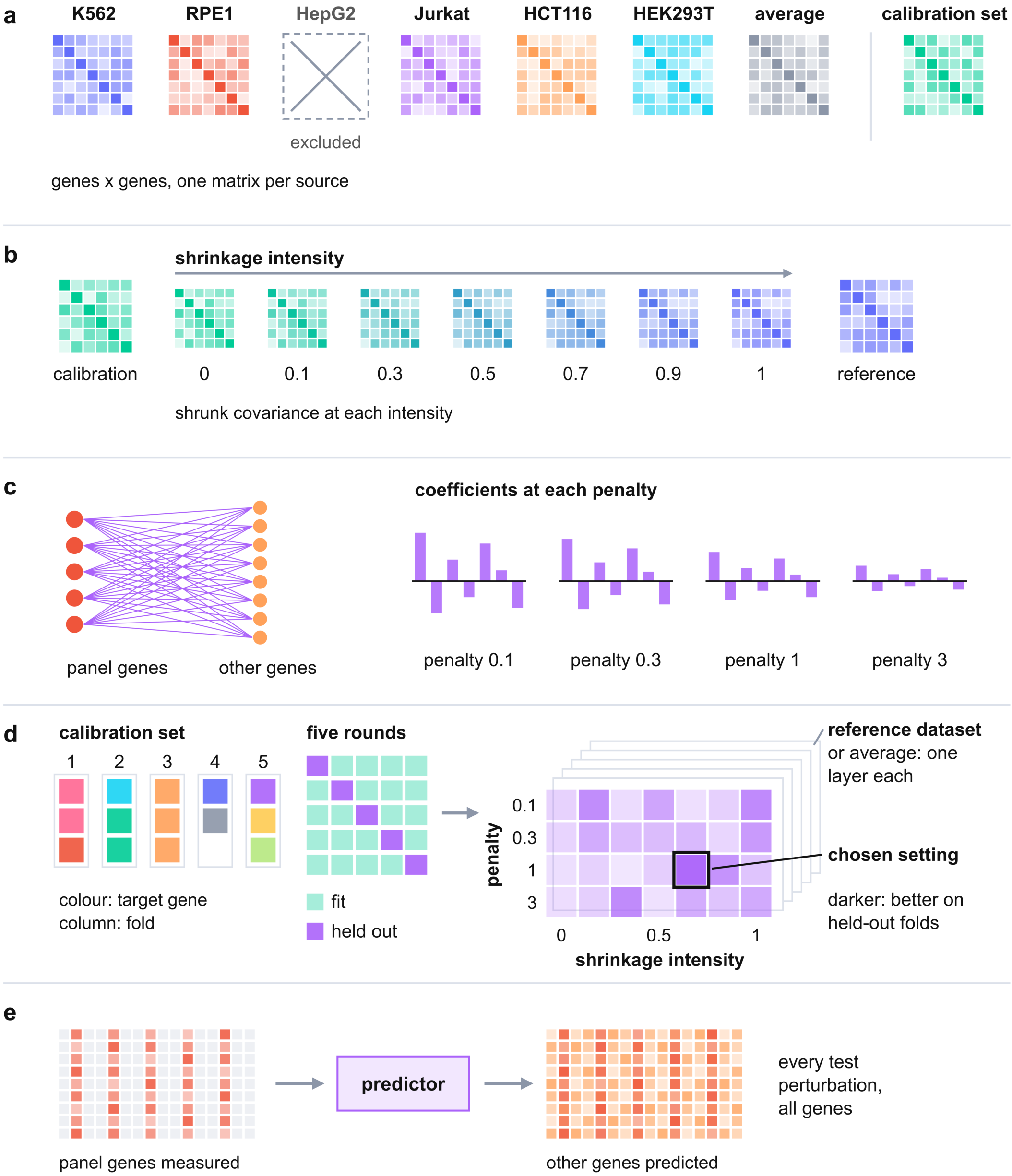

a
K562
RPE1
HepG2
excluded
Jurkat
HCT116
HEK293T
average
calibration set
genes x genes, one matrix per source
b
shrinkage intensity
calibration
0
0.1
0.3
0.5
0.7
0.9
1
reference
shrunk covariance at each intensity
c
panel genes
other genes
coefficients at each penalty
penalty 0.1
penalty 0.3
penalty 1
penalty 3
d
calibration set
1
2
3
4
5
colour: target gene
column: fold
five rounds
fit
held out
penalty
0.1
0.3
1
3
0
0.5
1
shrinkage intensity
reference dataset
or average: one
layer each
chosen setting
darker: better on
held-out folds
e
panel genes measured
predictor
other genes predicted
every test
perturbation,
all genes

**Supplementary Figure 6.** Model. (a) Covariance of each reference dataset, of their average and of the calibration set. (b) Shrinkage of the calibration-set covariance toward the reference covariance. (c) Ridge regression of the other genes on the panel genes at four penalties. (d) Five-fold cross-validation within the calibration set, with the perturbations of one target gene in one fold, over all shrinkage intensities, penalties and reference datasets. (e) The chosen setting, refitted on the whole calibration set, predicts every test perturbation.

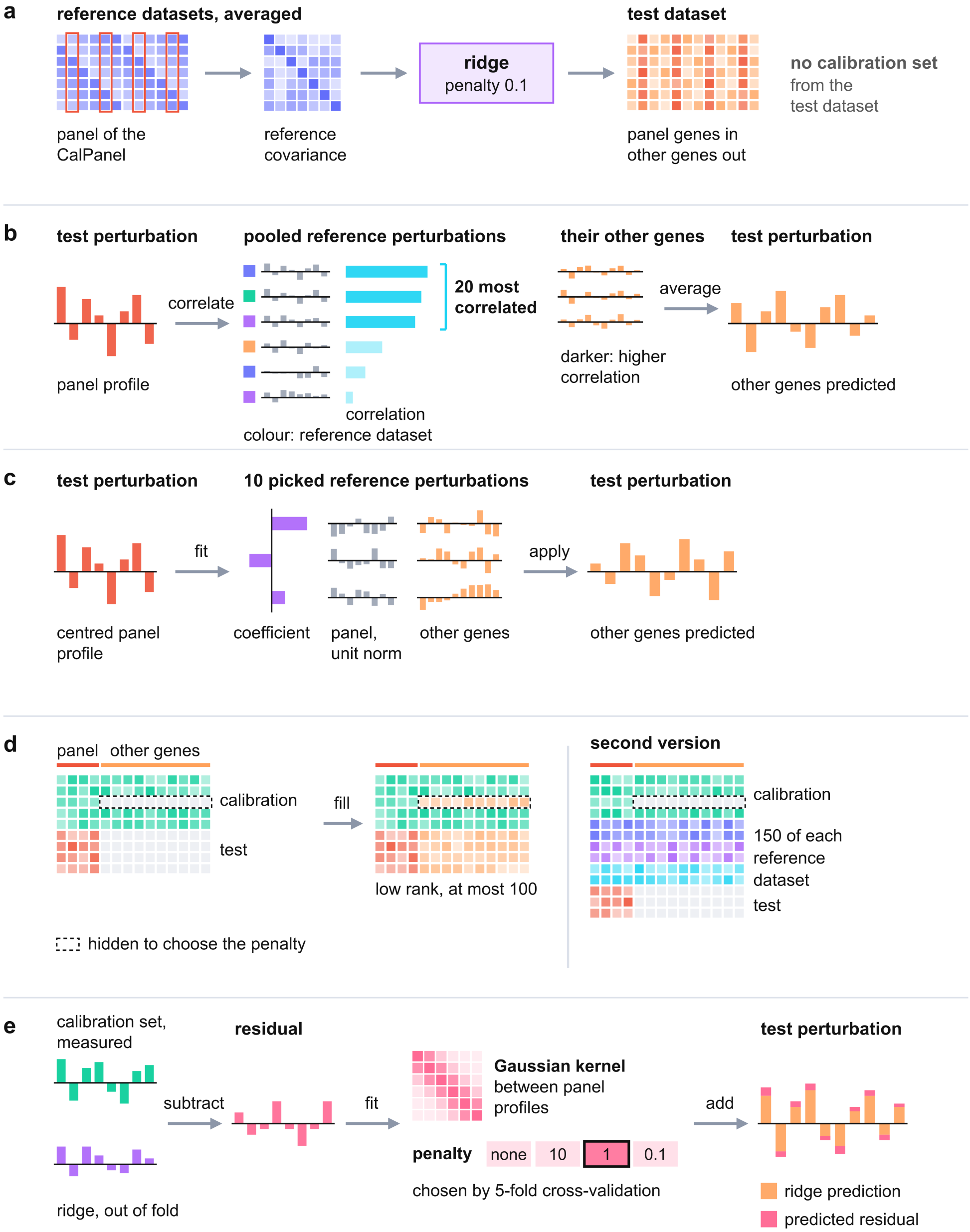

a
reference datasets, averaged
panel of the CalPanel
reference covariance
ridge
penalty 0.1
test dataset
panel genes in
other genes out
no calibration set
from the
test dataset
b
test perturbation
panel profile
correlate
pooled reference perturbations
20 most correlated
correlation
colour: reference dataset
their other genes
darker: higher correlation
average
test perturbation
other genes predicted
c
test perturbation
centred panel profile
fit
10 picked reference perturbations
coefficient
panel, unit norm
other genes
apply
test perturbation
other genes predicted
d
panel
other genes
calibration
test
fill
low rank, at most 100
hidden to choose the penalty
second version
calibration
150 of each reference dataset
test
e
calibration set, measured
ridge, out of fold
subtract
residual
fit
Gaussian kernel
between panel profiles
penalty
none
10
1
0.1
chosen by 5-fold cross-validation
add
test perturbation
ridge prediction
predicted residual

**Supplementary Figure 7.** Comparator methods. (a) Ridge regression with the average reference covariance and no calibration set. (b) k-nearest-neighbour regression on reference perturbations by correlation of panel profiles. (c) Orthogonal matching pursuit over reference perturbations. (d) Low-rank matrix completion of the calibration and test matrix, with and without reference rows. (e) Kernel ridge regression of the residuals of the ridge model.

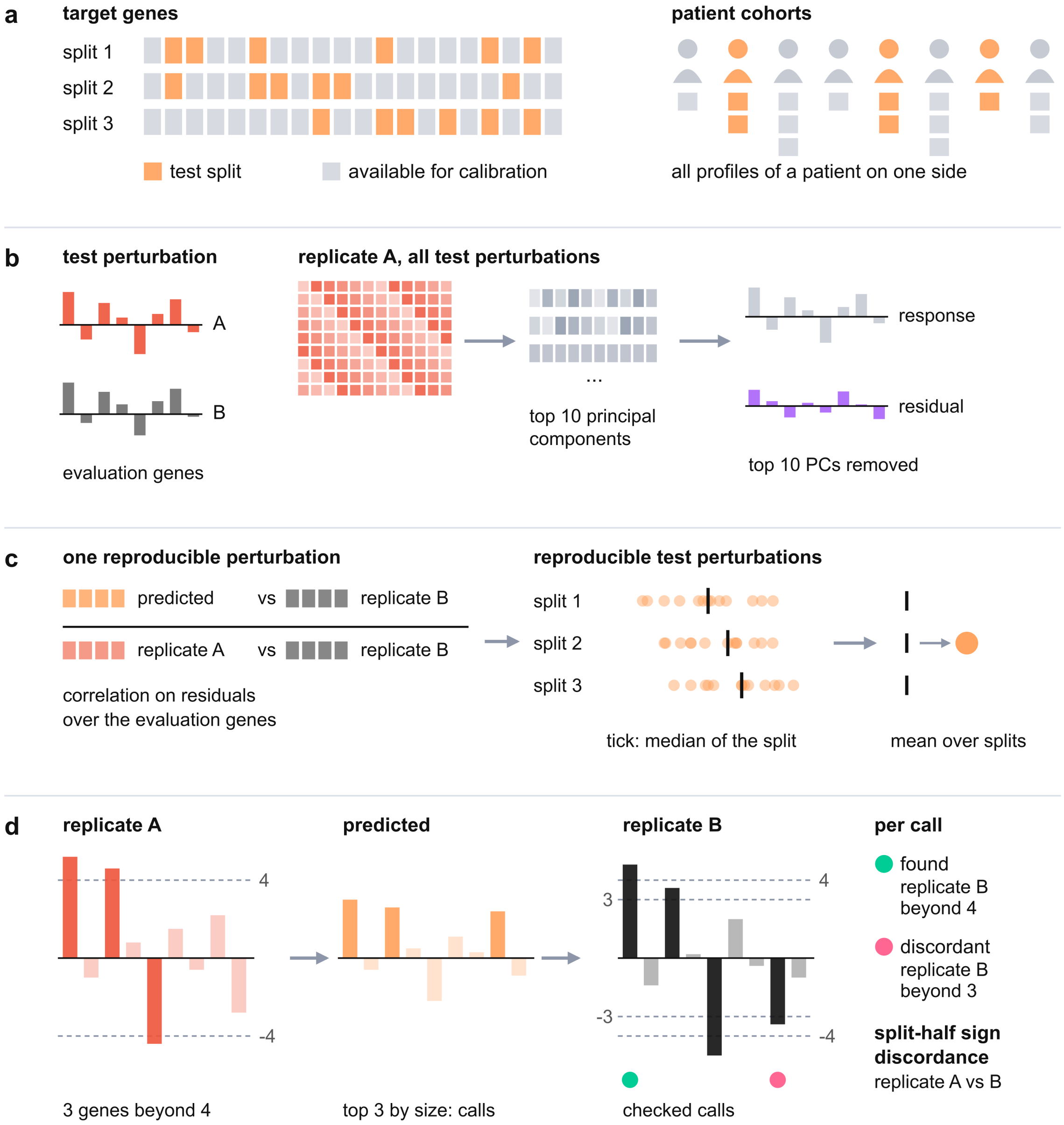

a
target genes
split 1
split 2
split 3
test split
available for calibration
patient cohorts
all profiles of a patient on one side
b
test perturbation
A
B
evaluation genes
replicate A, all test perturbations
...
top 10 principal components
response
residual
top 10 PCs removed
c
one reproducible perturbation
predicted vs replicate B
replicate A vs replicate B
correlation on residuals over the evaluation genes
reproducible test perturbations
split 1
split 2
split 3
tick: median of the split
mean over splits
d
replicate A
4
-4
3 genes beyond 4
predicted
top 3 by size: calls
replicate B
4
3
-3
-4
checked calls
per call
found
replicate B beyond 4
discordant
replicate B beyond 3
split-half sign discordance
replicate A vs B

**Supplementary Figure 8.** Evaluation. (a) Test splits of target genes, and of patients in the cohorts. (b) Residual profiles after removal of the top 10 principal components. (c) Replicate-normalised correlation, the residual correlation of the predicted profile with replicate B divided by that of replicate A with replicate B, median over reproducible test perturbations per split and mean over splits. A value of 1 means agreement with replicate B equal to that of replicate A. (d) Calls of differentially expressed genes, recall, sign discordance and split-half sign discordance.

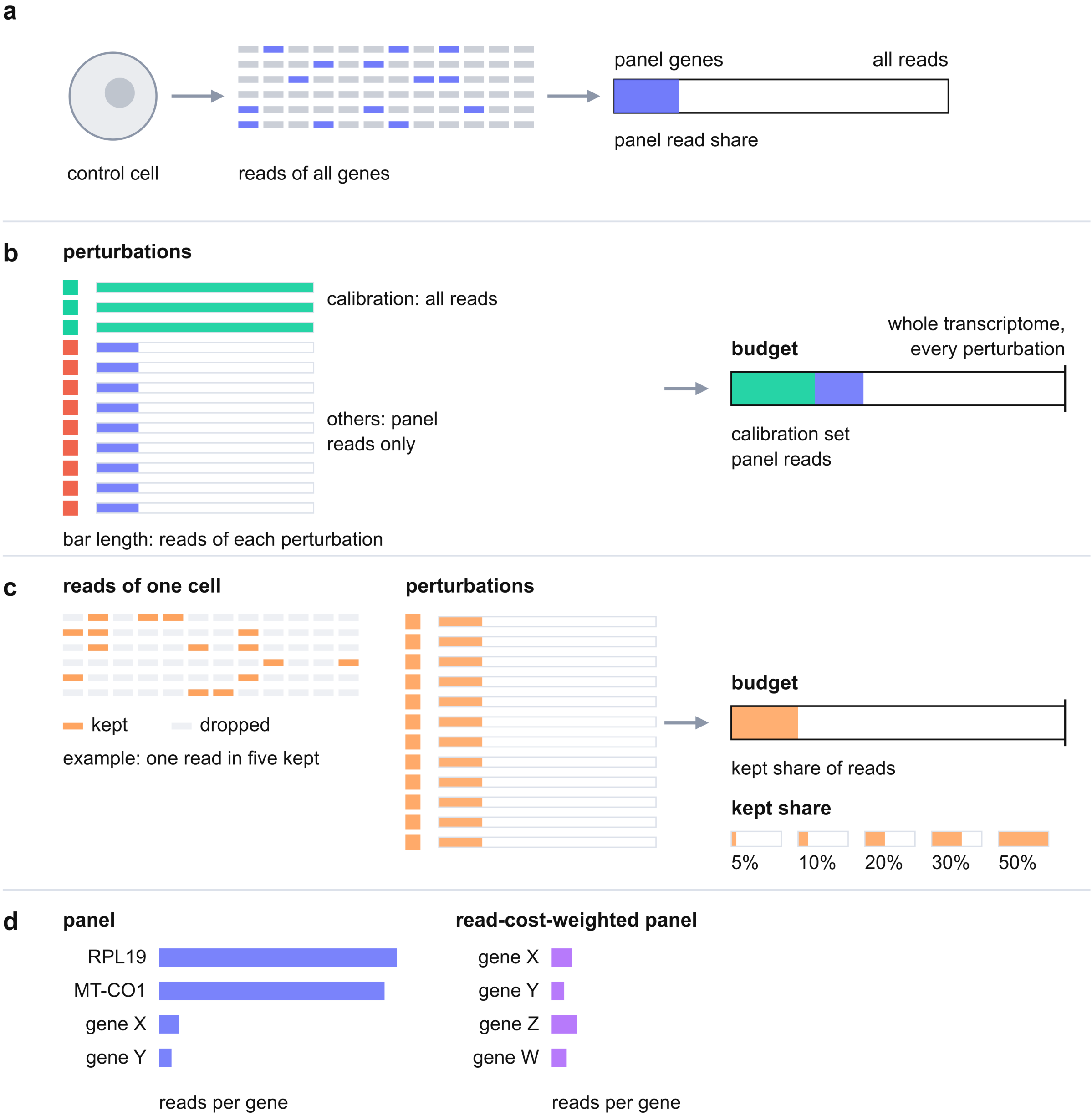

a
control cell
reads of all genes
panel genes
all reads
panel read share
b
perturbations
calibration: all reads
others: panel reads only
bar length: reads of each perturbation
budget
whole transcriptome, every perturbation
calibration set
panel reads
c
reads of one cell
kept
dropped
example: one read in five kept
perturbations
budget
kept share of reads
kept share
5%
10%
20%
30%
50%
d
panel
RPL19
MT-CO1
gene X
gene Y
reads per gene
read-cost-weighted panel
gene X
gene Y
gene Z
gene W
reads per gene

**Supplementary Figure 9.** Cost model. (a) Fraction of the reads on the panel genes in control cells. (b) Cost of CalPanel: panel reads for perturbations outside the calibration set and all reads for the calibration set. (c) Comparator: every perturbation sequenced across the whole transcriptome with binomial thinning of the reads. (d) Read-cost-weighted panel.

**Supplementary Table 1a.** Replicate-normalised correlation at 100 calibration perturbations, calibration set selection: random. CalPanel combines selection on panel response magnitude with the chosen reference dataset and the calibration set. K562 target strength, response magnitude of the target gene in the K562 reference dataset, applicable to genetic perturbations only. In the K562 test datasets, from which the K562 reference dataset was excluded, the columns labelled K562 reference used the RPE1 reference dataset. CRISPRi, CRISPR interference. CRISPRa, CRISPR activation. iPSC, induced pluripotent stem cells.

| Dataset | K562 reference only | Chosen reference only | Calibration set only | K562 reference and calibration set | Reference covariance and calibration set | Chosen reference and calibration set | K562 reference and weighted calibration set | Chosen reference and weighted calibration set |
|---|---:|---:|---:|---:|---:|---:|---:|---:|
| RPE1 | 0.45 | 0.71 | 0.57 | 0.78 | 0.99 | 0.99 | 0.78 | 0.99 |
| HepG2 | 0.43 | 0.71 | 0.47 | 0.70 | 0.93 | 0.93 | 0.68 | 0.93 |
| Jurkat | 0.55 | 0.72 | 0.44 | 0.77 | 0.90 | 0.90 | 0.77 | 0.90 |
| HCT116 | 0.62 | 0.79 | 0.17 | 0.73 | 0.92 | 0.79 | 0.73 | 0.79 |
| HEK293T | 0.41 | 0.64 | 0.20 | 0.46 | 0.63 | 0.64 | 0.46 | 0.64 |
| iPSC (KOLF2.1J) | 0.38 | 0.58 | 0.24 | 0.59 | 0.73 | 0.73 | 0.58 | 0.70 |
| CD4 T cells, rest | 0.28 | 0.38 | 0.29 | 0.50 | 0.51 | 0.51 | 0.49 | 0.52 |
| CD4 T cells, 8 h stimulation | 0.27 | 0.38 | 0.25 | 0.40 | 0.50 | 0.50 | 0.39 | 0.45 |
| CD4 T cells, 48 h stimulation | 0.28 | 0.27 | 0.37 | 0.56 | 0.49 | 0.46 | 0.55 | 0.47 |
| K562 CRISPRa | 0.14 | 0.18 | 0.35 | 0.42 | 0.43 | 0.43 | 0.42 | 0.44 |
| K562 188 drugs | 0.30 | 0.53 | 0.57 | 0.78 | 0.94 | 1.01 | 0.76 | 0.91 |
| A549 188 drugs | 0.26 | 0.39 | 0.73 | 0.86 | 0.88 | 0.88 | 0.86 | 0.88 |
| MCF7 188 drugs | 0.24 | 0.39 | 0.49 | 0.63 | 0.76 | 0.76 | 0.62 | 0.72 |

**Supplementary Table 1b.** Replicate-normalised correlation at 100 calibration perturbations, calibration set selection: K562 target strength. CalPanel combines selection on panel response magnitude with the chosen reference dataset and the calibration set. K562 target strength, response magnitude of the target gene in the K562 reference dataset, applicable to genetic perturbations only. In the K562 test datasets, from which the K562 reference dataset was excluded, the columns labelled K562 reference used the RPE1 reference dataset. CRISPRi, CRISPR interference. CRISPRa, CRISPR activation. iPSC, induced pluripotent stem cells.

| Dataset | K562 reference only | Chosen reference only | Calibration set only | K562 reference and calibration set | Reference covariance and calibration set | Chosen reference and calibration set | K562 reference and weighted calibration set | Chosen reference and weighted calibration set |
|---|---:|---:|---:|---:|---:|---:|---:|---:|
| RPE1 | 0.45 | 0.71 | 0.63 | 0.88 | 1.04 | 1.04 | 0.88 | 1.04 |
| HepG2 | 0.45 | 0.71 | 0.54 | 0.84 | 0.99 | 0.99 | 0.84 | 0.99 |
| Jurkat | 0.55 | 0.72 | 0.54 | 0.89 | 1.03 | 1.03 | 0.89 | 1.03 |
| HCT116 | 0.62 | 0.96 | 0.55 | 0.91 | 1.10 | 1.10 | 0.91 | 1.10 |
| HEK293T | 0.41 | 0.65 | 0.31 | 0.56 | 0.74 | 0.74 | 0.56 | 0.74 |
| iPSC (KOLF2.1J) | 0.38 | 0.58 | 0.39 | 0.75 | 0.85 | 0.85 | 0.75 | 0.85 |
| CD4 T cells, rest | 0.28 | 0.39 | 0.40 | 0.60 | 0.65 | 0.65 | 0.60 | 0.67 |
| CD4 T cells, 8 h stimulation | 0.28 | 0.40 | 0.30 | 0.42 | 0.52 | 0.52 | 0.42 | 0.52 |
| CD4 T cells, 48 h stimulation | 0.29 | 0.34 | 0.65 | 0.83 | 0.83 | 0.83 | 0.83 | 0.83 |
| K562 CRISPRa | 0.14 | 0.18 | 0.37 | 0.39 | 0.41 | 0.41 | 0.39 | 0.41 |
| K562 188 drugs | 0.30 | 0.53 | 0.57 | 0.78 | 0.94 | 1.01 | 0.76 | 0.91 |
| A549 188 drugs | 0.26 | 0.39 | 0.73 | 0.86 | 0.88 | 0.88 | 0.86 | 0.88 |
| MCF7 188 drugs | 0.24 | 0.39 | 0.49 | 0.63 | 0.76 | 0.76 | 0.62 | 0.72 |

**Supplementary Table 1c.** Replicate-normalised correlation at 100 calibration perturbations, calibration set selection: diverse panel profiles. CalPanel combines selection on panel response magnitude with the chosen reference dataset and the calibration set. K562 target strength, response magnitude of the target gene in the K562 reference dataset, applicable to genetic perturbations only. In the K562 test datasets, from which the K562 reference dataset was excluded, the columns labelled K562 reference used the RPE1 reference dataset. CRISPRi, CRISPR interference. CRISPRa, CRISPR activation. iPSC, induced pluripotent stem cells.

| Dataset | K562 reference only | Chosen reference only | Calibration set only | K562 reference and calibration set | Reference covariance and calibration set | Chosen reference and calibration set | K562 reference and weighted calibration set | Chosen reference and weighted calibration set |
|---|---:|---:|---:|---:|---:|---:|---:|---:|
| RPE1 | 0.45 | 0.71 | 0.88 | 0.99 | 1.06 | 1.06 | 0.99 | 1.06 |
| HepG2 | 0.45 | 0.71 | 0.90 | 1.00 | 1.09 | 1.09 | 1.00 | 1.09 |

| Dataset | K562 reference only | Chosen reference only | Calibration set only | K562 reference and calibration set | Reference covariance and calibration set | Chosen reference and calibration set | K562 reference and weighted calibration set | Chosen reference and weighted calibration set |
|---|---:|---:|---:|---:|---:|---:|---:|---:|
| Jurkat | 0.55 | 0.72 | 0.81 | 0.97 | 1.08 | 1.08 | 0.97 | 1.08 |
| HCT116 | 0.62 | 0.98 | 0.81 | 1.04 | 1.24 | 1.24 | 1.04 | 1.24 |
| HEK293T | 0.41 | 0.65 | 0.36 | 0.59 | 0.74 | 0.74 | 0.58 | 0.74 |
| iPSC (KOLF2.1J) | 0.38 | 0.58 | 0.60 | 0.84 | 0.92 | 0.92 | 0.84 | 0.92 |
| CD4 T cells, rest | 0.28 | 0.39 | 0.46 | 0.54 | 0.64 | 0.64 | 0.54 | 0.64 |
| CD4 T cells, 8 h stimulation | 0.28 | 0.40 | 0.42 | 0.55 | 0.62 | 0.62 | 0.55 | 0.62 |
| CD4 T cells, 48 h stimulation | 0.29 | 0.34 | 0.64 | 0.78 | 0.87 | 0.87 | 0.78 | 0.87 |
| K562 CRISPRa | 0.14 | 0.18 | 0.38 | 0.43 | 0.44 | 0.44 | 0.43 | 0.43 |
| K562 188 drugs | 0.30 | 0.56 | 1.18 | 1.33 | 1.40 | 1.40 | 1.33 | 1.40 |
| A549 188 drugs | 0.26 | 0.39 | 0.78 | 0.83 | 0.86 | 0.86 | 0.83 | 0.86 |
| MCF7 188 drugs | 0.24 | 0.41 | 1.05 | 1.06 | 1.15 | 1.15 | 1.06 | 1.15 |

**Supplementary Table 1d.** Replicate-normalised correlation at 100 calibration perturbations, calibration set selection: panel response magnitude. CalPanel combines selection on panel response magnitude with the chosen reference dataset and the calibration set. K562 target strength, response magnitude of the target gene in the K562 reference dataset, applicable to genetic perturbations only. In the K562 test datasets, from which the K562 reference dataset was excluded, the columns labelled K562 reference used the RPE1 reference dataset. CRISPRi, CRISPR interference. CRISPRa, CRISPR activation. iPSC, induced pluripotent stem cells.

| Dataset | K562 reference only | Chosen reference only | Calibration set only | K562 reference and calibration set | Reference covariance and calibration set | Chosen reference and calibration set | K562 reference and weighted calibration set | Chosen reference and weighted calibration set |
|---|---:|---:|---:|---:|---:|---:|---:|---:|
| RPE1 | 0.43 | 0.71 | 0.77 | 1.00 | 1.14 | 1.14 | 1.00 | 1.14 |
| HepG2 | 0.45 | 0.71 | 0.96 | 1.10 | 1.21 | 1.21 | 1.10 | 1.21 |
| Jurkat | 0.55 | 0.72 | 0.64 | 0.93 | 1.05 | 1.05 | 0.93 | 1.05 |
| HCT116 | 0.65 | 0.98 | 0.88 | 1.06 | 1.28 | 1.28 | 1.06 | 1.28 |

| Dataset | K562 reference only | Chosen reference only | Calibration set only | K562 reference and calibration set | Reference covariance and calibration set | Chosen reference and calibration set | K562 reference and weighted calibration set | Chosen reference and weighted calibration set |
|---|---:|---:|---:|---:|---:|---:|---:|---:|
| HEK293T | 0.41 | 0.63 | 0.33 | 0.64 | 0.73 | 0.73 | 0.64 | 0.73 |
| iPSC (KOLF2.1J) | 0.38 | 0.58 | 0.57 | 0.92 | 1.05 | 1.05 | 0.92 | 1.05 |
| CD4 T cells, rest | 0.28 | 0.39 | 0.43 | 0.56 | 0.60 | 0.60 | 0.52 | 0.56 |
| CD4 T cells, 8 h stimulation | 0.28 | 0.40 | 0.46 | 0.57 | 0.62 | 0.62 | 0.57 | 0.62 |
| CD4 T cells, 48 h stimulation | 0.28 | 0.34 | 0.63 | 0.78 | 0.83 | 0.83 | 0.78 | 0.83 |
| K562 CRISPRa | 0.14 | 0.18 | 0.33 | 0.41 | 0.44 | 0.44 | 0.41 | 0.44 |
| K562 188 drugs | 0.30 | 0.56 | 1.62 | 1.74 | 1.82 | 1.82 | 1.74 | 1.82 |
| A549 188 drugs | 0.26 | 0.40 | 1.36 | 1.43 | 1.44 | 1.44 | 1.43 | 1.44 |
| MCF7 188 drugs | 0.24 | 0.41 | 1.06 | 1.16 | 1.22 | 1.22 | 1.16 | 1.22 |

**Supplementary Table 2.** Leave-one-test-dataset-out choice among all combinations of calibration set selection and model at 100 calibration perturbations.

| Left-out dataset | Chosen | Replicate-normalised correlation, chosen | Replicate-normalised correlation, best | Difference |
|---|---|---:|---:|---:|
| RPE1 | Panel response magnitude, reference covariance and calibration set | 1.135 | 1.135 | 0.000 |
| HepG2 | Panel response magnitude, reference covariance and calibration set | 1.207 | 1.207 | 0.000 |
| Jurkat | Panel response magnitude, reference covariance and calibration set | 1.054 | 1.076 | 0.022 |
| HCT116 | Panel response magnitude, reference covariance and calibration set | 1.278 | 1.278 | 0.000 |

| Left-out dataset | Chosen | Replicate-normalised correlation, chosen | Replicate-normalised correlation, best | Difference |
| --- | --- | ---: | ---: | ---: |
| HEK293T | Panel response magnitude, reference covariance and calibration set | 0.728 | 0.739 | 0.010 |
| iPSC (KOLF2.1J) | Panel response magnitude, reference covariance and calibration set | 1.051 | 1.051 | 0.000 |
| CD4 T cells, rest | Panel response magnitude, reference covariance and calibration set | 0.603 | 0.673 | 0.070 |
| CD4 T cells, 8 h stimulation | Panel response magnitude, reference covariance and calibration set | 0.625 | 0.625 | 0.000 |
| CD4 T cells, 48 h stimulation | Panel response magnitude, reference covariance and calibration set | 0.826 | 0.865 | 0.039 |
| K562 CRISPRa | Panel response magnitude, reference covariance and calibration set | 0.437 | 0.437 | 0.001 |
| K562 188 drugs | Panel response magnitude, reference covariance and calibration set | 1.816 | 1.816 | 0.000 |
| A549 188 drugs | Panel response magnitude, reference covariance and calibration set | 1.437 | 1.437 | 0.000 |
| MCF7 188 drugs | Panel response magnitude, reference covariance and calibration set | 1.218 | 1.218 | 0.000 |

**Supplementary Table 3.** Replicate-normalised correlation at 100 calibration perturbations with all perturbations of test targets removed from every reference dataset.

| Dataset | CalPanel | Test targets removed |
| --- | ---: | ---: |
| RPE1 | 1.135 | 1.086 |
| HepG2 | 1.207 | 1.180 |
| Jurkat | 1.054 | 1.004 |
| HCT116 | 1.278 | 1.255 |
| HEK293T | 0.728 | 0.716 |

| Dataset | CalPanel | Test targets removed |
|---|---:|---:|
| iPSC (KOLF2.1J) | 1.051 | 1.028 |
| CD4 T cells, rest | 0.603 | 0.604 |
| CD4 T cells, 8 h stimulation | 0.625 | 0.618 |
| CD4 T cells, 48 h stimulation | 0.826 | 0.820 |
| K562 CRISPRa | 0.437 | 0.437 |
| K562 188 drugs | 1.816 | 1.816 |
| A549 188 drugs | 1.437 | 1.437 |
| MCF7 188 drugs | 1.218 | 1.218 |

**Supplementary Table 4.** Replicate-normalised correlation of every method by number of calibration perturbations. Empty cells, pool too small for the calibration set size. k-NN, k-nearest-neighbour. OMP, orthogonal matching pursuit. Numbers after the method, calibration set size.

| Dataset | k-NN regression | OMP | Reference covariance | CalPanel 25 | CalPanel 50 | CalPanel 100 | CalPanel 200 | CalPanel 400 |
|---|---:|---:|---:|---:|---:|---:|---:|---:|
| RPE1 | 0.31 | 0.41 | 0.71 | 0.86 | 0.95 | 1.14 | 1.26 | 1.39 |
| HepG2 | 0.40 | 0.43 | 0.71 | 0.86 | 1.00 | 1.21 | 1.40 | 1.51 |
| Jurkat | 0.44 | 0.46 | 0.72 | 0.90 | 0.97 | 1.05 | 1.20 | 1.38 |
| HCT116 | 0.81 | 0.66 | 0.98 | 1.14 | 1.17 | 1.28 | 1.27 | 1.26 |
| HEK293T | 0.29 | 0.39 | 0.63 | 0.66 | 0.72 | 0.73 | 0.75 | 0.80 |
| iPSC (KOLF2.1J) | 0.30 | 0.27 | 0.57 | 0.66 | 0.82 | 1.05 | 1.08 | 1.16 |
| CD4 T cells, rest | 0.28 | 0.19 | 0.39 | 0.51 | 0.57 | 0.60 | 0.69 | 0.89 |
| CD4 T cells, 8 h stimulation | 0.21 | 0.18 | 0.41 | 0.50 | 0.58 | 0.62 | 0.66 | 0.72 |
| CD4 T cells, 48 h stimulation | 0.22 | 0.17 | 0.34 | 0.71 | 0.76 | 0.83 | 0.97 | 1.08 |
| K562 CRISPRa | 0.07 | 0.08 | 0.18 | 0.22 | 0.27 | 0.44 | | |
| K562 188 drugs | 0.22 | 0.21 | 0.62 | 1.09 | 1.62 | 1.82 | 1.75 | 1.64 |
| A549 188 drugs | 0.15 | 0.11 | 0.41 | 0.54 | 1.11 | 1.44 | 1.76 | 1.72 |
| MCF7 188 drugs | 0.19 | 0.16 | 0.41 | 0.52 | 0.79 | 1.22 | 1.32 | 1.32 |

**Table S4 (continued).**

| Dataset | Random calibration set 25 | Random calibration set 50 | Random calibration set 100 | Random calibration set 200 | Random calibration set 400 | Matrix completion 25 | Matrix completion 50 | Matrix completion 100 | Matrix completion with reference rows 100 | Kernel ridge of residuals 100 |
|---|---|---|---|---|---|---|---|---|---|---|
| RPE1 | 0.84 | 0.90 | 0.99 | 1.10 | 1.25 | 0.16 | 0.36 | 0.70 | 0.51 | 1.08 |
| HepG2 | 0.77 | 0.82 | 0.93 | 1.04 | 1.21 | 0.13 | 0.41 | 0.88 | 0.46 | 1.11 |
| Jurkat | 0.75 | 0.83 | 0.90 | 1.02 | 1.12 | 0.11 | 0.33 | 0.62 | 0.53 | 1.00 |
| HCT116 | 0.81 | 0.79 | 0.79 | 0.94 | 0.94 | 0.57 | 0.80 | 0.90 | 0.91 | 1.28 |
| HEK293T | 0.64 | 0.63 | 0.64 | 0.77 | 0.85 | 0.10 | 0.17 | 0.31 | 0.41 | 0.82 |
| iPSC (KOLF2.1J) | 0.43 | 0.65 | 0.73 | 0.80 | 0.90 | 0.11 | 0.28 | 0.48 | 0.69 | 1.04 |
| CD4 T cells, rest | 0.34 | 0.45 | 0.51 | 0.57 | 0.72 | 0.21 | 0.33 | 0.37 | 0.46 | 0.60 |
| CD4 T cells, 8 h stimulation | 0.36 | 0.36 | 0.50 | 0.53 | 0.62 | 0.21 | 0.32 | 0.40 | 0.31 | 0.62 |
| CD4 T cells, 48 h stimulation | 0.30 | 0.24 | 0.46 | 0.74 | 0.98 | 0.32 | 0.43 | 0.59 | 0.63 | 0.85 |
| K562 CRISPRa | 0.21 | 0.33 | 0.43 | | | 0.01 | 0.11 | 0.34 | 0.13 | 0.43 |
| K562 188 drugs | 0.53 | 0.88 | 1.01 | 1.12 | 1.38 | 0.51 | 1.14 | 1.45 | 1.23 | 1.74 |
| A549 188 drugs | 0.51 | 0.70 | 0.88 | 1.15 | 1.57 | 0.15 | 0.82 | 1.21 | 0.77 | 1.36 |
| MCF7 188 drugs | 0.52 | 0.62 | 0.76 | 0.98 | 1.23 | 0.16 | 0.41 | 1.01 | 0.52 | 1.17 |

**Supplementary Table 5.** Replicate-normalised correlation in the further test datasets, mean over three splits. Calibration set, number of calibration perturbations of CalPanel, matrix completion and random calibration sets. Responders, reproducible test perturbations per split. k-NN, k-nearest-neighbour. OMP, orthogonal matching pursuit. UPR, unfolded protein response. CRISPRi, CRISPR interference. CRISPRa, CRISPR activation.

| Dataset | Calibration set | Responders | CalPanel | Reference covariance | k-NN regression | OMP | Matrix completion | Random calibration set |
|---|---|---|---|---|---|---|---|---|
| K562 UPR, CRISPRi | 50 | 20.0 | 0.75 | 0.38 | 0.19 | 0.24 | 0.53 | 0.66 |
| Neurons, CRISPRi | 100 | 8.0 | 1.67 | 0.56 | -0.08 | 0.07 | 1.98 | 1.58 |

| Dataset | Calibration set | Responders | CalPanel | Reference covariance | k-NN regression | OMP | Matrix completion | Random calibration set |
|---|---:|---:|---:|---:|---:|---:|---:|---:|
| Neurons, CRISPRa | 50 | 10.7 | 1.45 | 0.31 | 0.35 | 0.18 | 1.39 | 1.78 |

**Supplementary Table 6a.** Precision of significant Hallmark gene sets at the number of significant gene sets of replicate B. 100 calibration perturbations, mean over three splits.

| Dataset | CalPanel | Reference covariance | Matrix completion | Replicate A |
|---|---:|---:|---:|---:|
| RPE1 | 0.74 | 0.74 | 0.73 | 0.74 |
| HepG2 | 0.68 | 0.65 | 0.69 | 0.68 |
| Jurkat | 0.63 | 0.62 | 0.61 | 0.62 |
| HCT116 | 0.57 | 0.57 | 0.59 | 0.54 |
| HEK293T | 0.69 | 0.69 | 0.70 | 0.62 |
| iPSC (KOLF2.1J) | 0.55 | 0.51 | 0.57 | 0.53 |
| CD4 T cells, rest | 0.57 | 0.53 | 0.55 | 0.50 |
| CD4 T cells, 8 h stimulation | 0.42 | 0.37 | 0.40 | 0.41 |
| CD4 T cells, 48 h stimulation | 0.47 | 0.38 | 0.45 | 0.42 |
| K562 CRISPRa | 0.73 | 0.60 | 0.73 | 0.80 |
| K562 188 drugs | 0.63 | 0.51 | 0.64 | 0.58 |
| A549 188 drugs | 0.69 | 0.62 | 0.70 | 0.70 |
| MCF7 188 drugs | 0.65 | 0.54 | 0.68 | 0.74 |

**Supplementary Table 6b.** Precision of significant Gene Ontology (GO) biological process terms at the number of significant terms of replicate B. 100 calibration perturbations, mean over three splits.

| Dataset | CalPanel | Reference covariance | Matrix completion | Replicate A |
|---|---:|---:|---:|---:|
| RPE1 | 0.62 | 0.60 | 0.61 | 0.59 |
| HepG2 | 0.53 | 0.52 | 0.54 | 0.52 |
| Jurkat | 0.46 | 0.44 | 0.43 | 0.42 |
| HCT116 | 0.41 | 0.39 | 0.39 | 0.38 |
| HEK293T | 0.61 | 0.60 | 0.61 | 0.50 |
| iPSC (KOLF2.1J) | 0.35 | 0.28 | 0.35 | 0.30 |
| CD4 T cells, rest | 0.36 | 0.32 | 0.34 | 0.28 |
| CD4 T cells, 8 h stimulation | 0.31 | 0.29 | 0.27 | 0.32 |
| CD4 T cells, 48 h stimulation | 0.31 | 0.28 | 0.31 | 0.26 |
| K562 CRISPRa | 0.61 | 0.56 | 0.61 | 0.67 |

| Dataset | CalPanel | Reference covariance | Matrix completion | Replicate A |
|---|---:|---:|---:|---:|
| K562 188 drugs | 0.29 | 0.22 | 0.31 | 0.29 |
| A549 188 drugs | 0.47 | 0.42 | 0.48 | 0.42 |
| MCF7 188 drugs | 0.51 | 0.42 | 0.52 | 0.56 |

**Supplementary Table 6c.** Median Spearman correlation with replicate B of the responses of the 500 most variable genes outside the panel. 100 calibration perturbations, mean over three splits.

| Dataset | CalPanel | Reference covariance | Matrix completion | Replicate A |
|---|---:|---:|---:|---:|
| RPE1 | 0.63 | 0.59 | 0.61 | 0.56 |
| HepG2 | 0.48 | 0.41 | 0.46 | 0.42 |
| Jurkat | 0.44 | 0.40 | 0.41 | 0.36 |
| HCT116 | 0.08 | 0.07 | 0.07 | 0.05 |
| HEK293T | 0.21 | 0.19 | 0.20 | 0.12 |
| iPSC (KOLF2.1J) | 0.46 | 0.28 | 0.45 | 0.29 |
| CD4 T cells, rest | 0.07 | 0.04 | 0.07 | 0.07 |
| CD4 T cells, 8 h stimulation | 0.05 | 0.03 | 0.05 | 0.06 |
| CD4 T cells, 48 h stimulation | 0.05 | 0.03 | 0.05 | 0.06 |
| K562 CRISPRa | 0.75 | 0.51 | 0.71 | 0.81 |
| K562 188 drugs | 0.27 | 0.10 | 0.25 | 0.19 |
| A549 188 drugs | 0.54 | 0.39 | 0.52 | 0.44 |
| MCF7 188 drugs | 0.34 | 0.18 | 0.33 | 0.30 |

**Supplementary Table 6d.** Area under the receiver operating characteristic curve (AUROC) of pairs of target genes in a shared CORUM complex, test datasets with at least 5 such pairs in every split. 100 calibration perturbations, mean over three splits.

| Dataset | CalPanel | Reference covariance | Matrix completion | Replicate A | Replicate B | Permuted labels |
|---|---:|---:|---:|---:|---:|---:|
| RPE1 | 0.70 | 0.70 | 0.72 | 0.68 | 0.69 | 0.50 |
| HepG2 | 0.85 | 0.84 | 0.86 | 0.83 | 0.82 | 0.50 |
| Jurkat | 0.85 | 0.85 | 0.85 | 0.83 | 0.83 | 0.50 |
| iPSC (KOLF2.1J) | 0.89 | 0.87 | 0.93 | 0.83 | 0.83 | 0.49 |
| CD4 T cells, 48 h stimulation | 0.91 | 0.87 | 0.93 | 0.86 | 0.93 | 0.49 |

**Supplementary Table 7.** Published findings (Table 2) in every test dataset with test perturbations. Median score over test perturbations, the mean z-score of the genes of the set outside the panel, with the one-sided P value against 2,000 random gene sets of the same size in parentheses. Detected, detection in replicate B (expected sign and $P < 0.05$). CalPanel with 100 calibration perturbations (50 in the further test datasets with smaller calibration pools), ten splits.

| Finding | Dataset | Perturbations | Genes | Detected | Replicate B | Replicate A | CalPanel | Reference covariance | Matrix completion |
| --- | --- | ---: | ---: | --- | ---: | ---: | ---: | ---: | ---: |
| BET inhibition | A549 188 drugs | 2 | 1 | no | 2.35 (0.070) | 3.74 (0.025) | 3.01 (0.015) | 2.93 (0.004) | 2.49 (0.018) |
| BET inhibition | K562 188 drugs | 2 | 1 | yes | 1.86 (0.037) | 0.88 (0.129) | 1.03 (0.013) | 0.94 (0.002) | 0.84 (0.018) |
| BET inhibition | MCF7 188 drugs | 2 | 1 | yes | 15.37 (0.001) | 12.52 (0.001) | 9.20 (0.001) | 5.67 (0.002) | 6.72 (0.001) |
| Glucocorticoid response | A549 188 drugs | 4 | 3 | no | 0.19 (0.368) | 1.03 (0.011) | 0.92 (0.002) | 0.15 (0.190) | 0.56 (0.006) |
| Heat shock response | A549 188 drugs | 6 | 5 | yes | 2.16 (0.001) | 3.47 (0.001) | 0.91 (0.001) | 1.14 (0.001) | 0.69 (0.001) |
| Heat shock response | K562 188 drugs | 6 | 6 | no | 0.47 (0.101) | 0.15 (0.296) | 0.14 (0.191) | 0.18 (0.115) | 0.17 (0.141) |
| Heat shock response | MCF7 188 drugs | 5 | 5 | yes | 5.28 (0.001) | 5.21 (0.001) | 4.89 (0.001) | 2.62 (0.001) | 4.39 (0.001) |
| Integrated stress response | HCT116 | 5 | 4 | yes | 0.86 (0.003) | 2.28 (0.001) | 1.37 (0.001) | 1.33 (0.001) | 0.75 (0.001) |
| Integrated stress response | HEK293T | 3 | 3 | yes | 4.10 (0.001) | 5.56 (0.001) | 4.26 (0.001) | 4.43 (0.001) | 2.31 (0.001) |
| Integrated stress response | HepG2 | 19 | 3 | yes | 2.20 (0.003) | 2.21 (0.002) | 1.91 (0.002) | 1.66 (0.001) | 1.53 (0.003) |
| Integrated stress response | Jurkat | 20 | 3 | yes | 3.00 (0.002) | 2.87 (0.001) | 2.75 (0.002) | 2.42 (0.001) | 2.22 (0.002) |
| Integrated stress response | RPE1 | 20 | 3 | yes | 2.04 (0.004) | 1.84 (0.005) | 2.35 (0.002) | 3.75 (0.001) | 1.69 (0.003) |
| Integrated stress response | Neurons, CRISPRi | 2 | 6 | no | 0.48 (0.064) | 0.27 (0.124) | 0.03 (0.266) | -0.11 (0.746) | 0.08 (0.133) |
| p53 activation | HCT116 | 10 | 4 | no | 0.08 (0.268) | 0.78 (0.003) | 0.66 (0.001) | 0.99 (0.001) | 0.52 (0.001) |
| p53 activation | HepG2 | 79 | 3 | yes | 5.93 (0.001) | 5.76 (0.001) | 6.28 (0.001) | 2.92 (0.001) | 6.06 (0.001) |

| Finding | Dataset | Perturbations | Genes | Detected | Replicate B | Replicate A | CalPanel | Reference covariance | Matrix completion |
| --- | --- | ---: | ---: | --- | ---: | ---: | ---: | ---: | ---: |
| p53 activation | iPSC (KOLF2.1J) | 5 | 4 | no | 0.20 (0.150) | 0.40 (0.051) | 0.37 (0.004) | 0.11 (0.069) | 0.29 (0.003) |
| p53 activation | RPE1 | 79 | 2 | yes | 3.49 (0.001) | 3.19 (0.001) | 3.24 (0.001) | 3.12 (0.001) | 2.75 (0.001) |
| Unfolded protein response | K562 UPR, CRISPRi | 25 | 11 | yes | 1.26 (0.001) | 1.61 (0.001) | 1.41 (0.001) | 1.36 (0.001) | 1.26 (0.001) |
| Unfolded protein response | Neurons, CRISPRi | 3 | 11 | no | 0.01 (0.501) | 0.35 (0.042) | 0.12 (0.013) | 0.17 (0.001) | -0.04 (0.725) |
